# Homeostatic scaling of cortical inhibition and disinhibition confers functional resiliency against acute alcohol effects

**DOI:** 10.64898/2026.12.23.776284

**Authors:** Y. E. Ko, M. Saunders, V. Mamillapalli, L. Taxier, I. Razzaq, T. Kash, R. Huda

## Abstract

Prefrontal cortical function depends critically on balanced excitation and inhibition. In reduced systems, alcohol facilitates GABAergic transmission and suppresses excitatory NMDA receptor function. Together, these influences are expected to reduce cortical activity in response to acute alcohol exposure. We tested this hypothesis in vivo by using cell-type-specific two-photon calcium imaging in the anterior cingulate cortex (ACC) subdivision of the prefrontal cortex in awake mice. Acute alcohol had minimal effects on pyramidal neuron activity but attenuated the activity of parvalbumin (PV) and somatostatin (SST) expressing inhibitory neurons. Given tight excitation-inhibition coupling in the cortex, these results suggest homeostatic scaling of inhibitory activity curtails alcohol effects on excitatory pyramidal neurons. Vasoactive intestinal polypeptide (VIP) expressing interneurons predominantly target other GABAergic neurons, leading to disinhibitory excitation of pyramidal cells. Acute alcohol moderately decreased VIP neuron activity while simultaneously increasing synchronized population-level activity. Mimicking this effect with synchronous optogenetic activation of VIP neurons facilitated ACC population activity, suggesting that increased disinhibition during alcohol exposure maintains pyramidal neuron activity. Pharmacological blockade of acetylcholine muscarinic receptors blocked alcohol-induced VIP neuron synchronization and unveiled alcohol-induced suppression of pyramidal neuron activity, establishing a role for cholinergic neuromodulation in cortical alcohol resiliency. Remarkably, in mice exposed to chronic alcohol via repeated home cage drinking, acute alcohol robustly inhibited pyramidal neuron activity. These results together show that in the intact brain, homeostatic scaling of inhibition and disinhibition exerts circuit wide effects that protect against the suppressive effects of alcohol, and repeated drinking abrogates this cortical resiliency.

## Introduction

In the United States, approximately one in ten individuals meet the criteria for alcohol use disorder (AUD), yet fewer than 10% of those affected receive any form of treatment^1^. Moreover, currently available FDA-approved medications are significantly underprescribed^2, 3^. Both acute and long-term alcohol exposure pose significant health and bodily risks, yet progress in developing new treatments remains hindered by an incomplete understanding of the neural mechanisms through which acute and chronic alcohol alter brain function and behavior.

The prefrontal cortex (PFC) contains several key brain regions important for decision-making, motivation, and behavioral control^4, 5^. Long-term alcohol use leads to profound structural and functional changes in these circuits^6-9^. Dysfunction of the PFC is thought to underlie maladaptive behaviors like compulsive drinking, which significantly contributes to developing AUD^5^. Similarly, acute alcohol impairs PFC function in both humans and pre-clinical animal models^10-13^. Early alcohol-induced circuit-level changes in the PFC may underlie behavioral impairments that promote excessive drinking behavior. Yet, how acute alcohol exposure modulates PFC activity dynamics, especially in vivo, remains unclear.

A substantial body of work in humans and animal models suggests a largely suppressive effect of alcohol on PFC activity. Clinical evidence shows reduced PFC excitability following alcohol consumption^14^. Meanwhile, positron emission tomography (PET) studies demonstrate decreased cortical glucose metabolism following alcohol exposure^15-18^. However, these metabolic changes cannot be attributed exclusively to neuronal activity, as non-neuronal cells are also affected by alcohol^19^ and contribute substantially to brain metabolism and blood flow^20^. In vitro studies show that alcohol reduces persistent activity and up-state duration in PFC pyramidal (PYR) neurons^21, 22^, possibly by suppressing NMDA receptor-mediated excitatory post-synaptic currents (EPSCs)^23^. In parallel, alcohol potentiates inhibitory GABAergic currents^24^. The PFC receives dense long-range and neuromodulatory inputs, including cholinergic inputs from the basal forebrain^25, 26^, which are missing or altered in reduced preparations. Thus, while these preparations isolate the direct neurophysiological effects of alcohol, they do not fully capture the network dynamics that shape neuronal responses to acute alcohol exposure in vivo.

Emerging in vivo evidence from non-anesthetized animals suggests that intact circuits may effectively guard against the suppressive effect of alcohol on prefrontal cortical PYR neuron activity^27, 28^. For example, we recently showed that voluntary alcohol consumption in head-fixed mice has no effect on the activity of a majority of anterior cingulate cortex (ACC) PYR neurons measured via two-photon calcium imaging^29^. Local inhibitory GABAergic neurons play a critical role in shaping cortical network dynamics, and their diverse morphological and electrophysiological characteristics allow them to regulate many aspects of circuit function^30^. Despite this, how alcohol affects the single neuron and population level activity of the three major subtypes of cortical GABAergic interneurons remains unclear.

We used two-photon calcium imaging to examine acute alcohol effects on the activity of distinct ACC neuronal subtypes and the role of cholinergic neuromodulation in this process. Head-fixed mice were administered saline as control or a range of ethanol doses (0.5, 1.5, 2.0, 2.5g/kg). We found that, on average, putative ACC PYR neurons were largely resilient to alcohol-induced changes in activity, even at the highest tested dose (2.5g/kg). Our results suggest that this resiliency arises in part through alcohol effects on inhibitory neurons and highlights the importance of cholinergic neuromodulation in this process.

## Methods

### Animals

Male and female wildtype C57BL/6J mice or transgenic mice (VIP-Cre, Jax #031628; SST-Flp, Jax #031629; PV-Cre, Jax #017320, and L10a, JAX #042010) on the same background were bred in-house and group-housed in a temperature-controlled facility under a reversed 12 h light/dark cycle with ad libitum access to standard mouse chow and water. Mice aged 8–10 weeks of both sexes were used for two-photon calcium imaging experiments. All animal procedures were performed at Rutgers University in accordance with protocols approved by the Institutional Animal Care and Use Committee (PROTO202000004) and were consistent with NIH standards.

### Surgical procedures

Headplate implantation surgeries were performed under isoflurane anesthesia (4% for induction, 1–3% for maintenance). Body temperature was maintained at 37.5 °C using a heating pad (ATC2000, World Precision Instruments) integrated into the stereotaxic apparatus (Stoelting). Prior to surgery, mice received a subcutaneous injection of extended-release buprenorphine (3.25 mg/kg) to provide up to 72 h of postoperative analgesia. Meloxicam (10 mg/kg) was administered if additional pain management was required during recovery (additional details in Supplemental Methods)

### Two-photon calcium imaging

GCaMP fluorescence was recorded using a Bruker Ultima Investigator two-photon microscope equipped with a 16×/0.8 NA objective and a resonant–galvo scanning system. Images were acquired at a resolution of 512 x 512 pixels and a frame rate of 15 Hz. Excitation was provided by a tunable Ti:Sapphire laser (Insight X3, Spectra-Physics) set to 920 nm, delivering approximately 20–50 mW of power at the sample. GCaMP-expressing neurons in cortical layer 2/3 were imaged at 2× digital zoom, corresponding to depths of 200-300 μm below the pial surface. Recording field of views were centered in the ACC at approximately 0.3 mm anterior and 0.3 mm lateral to bregma. Mice were habituated to head fixation daily for 30-60 minutes for 5 days before the start of imaging experiments. (additional details on injection procedures, GCaMP fluorescence extraction and analysis in Supplemental Methods)

### Intermittent-access two-bottle choice alcohol drinking

Mice were subjected to an intermittent-access two-bottle choice paradigm. Mice were given 24h access to two bottles, one containing 20% (v/v) EtOH and the other containing water, on alternating days of the weekday, with water available ad libitum. On non-drinking days, the EtOH bottle was removed and replaced with water. Bottle positions were alternated between drinking sessions to minimize side preference (see additional details in Supplemental Methods).

## Results

### Acute alcohol has no significant effect on in vivo activity of ACC PYR neurons

We examined how acute alcohol affects spontaneous neuronal activity by performing in vivo two-photon calcium imaging in the ACC of awake, head-fixed mice. We virally expressed the green genetically encoded calcium indicator GCaMP8s in the ACC under control of the hSyn promoter to label all neurons (Fig. 1A). Given that excitatory neurons make up ∼80% of cortical neurons, we refer to these cells as putative pyramidal neurons (PYR) throughout. We recorded from GCaMP expressing ACC neurons 200-300µm below the pial surface (Fig. 1B). Mice were head-fixed under the two-photon microscope in darkness without any explicit cues or stimuli and allowed to habituate for 10 minutes. We imaged a field of view (FOV) within the ACC for a 10-minute pre-injection baseline, following which the mice were given an i.p. injection of one of four ethanol (EtOH) doses (0.5, 1.5, 2.0, or 2.5g/kg) or saline (0g/kg) as a control. Based on previous work, we expect these injections to generate a blood ethanol concentration of, respectively, 50, 150, 200, and 300mg/dL ^31-34^. Mice remained head-fixed during the i.p. injection, following which a 40-minute post-injection recording session of the same FOV was immediately initiated. We performed single neuron and population level analyses to compare neuronal activity during exposure to saline and various EtOH doses.

**Figure 1.**
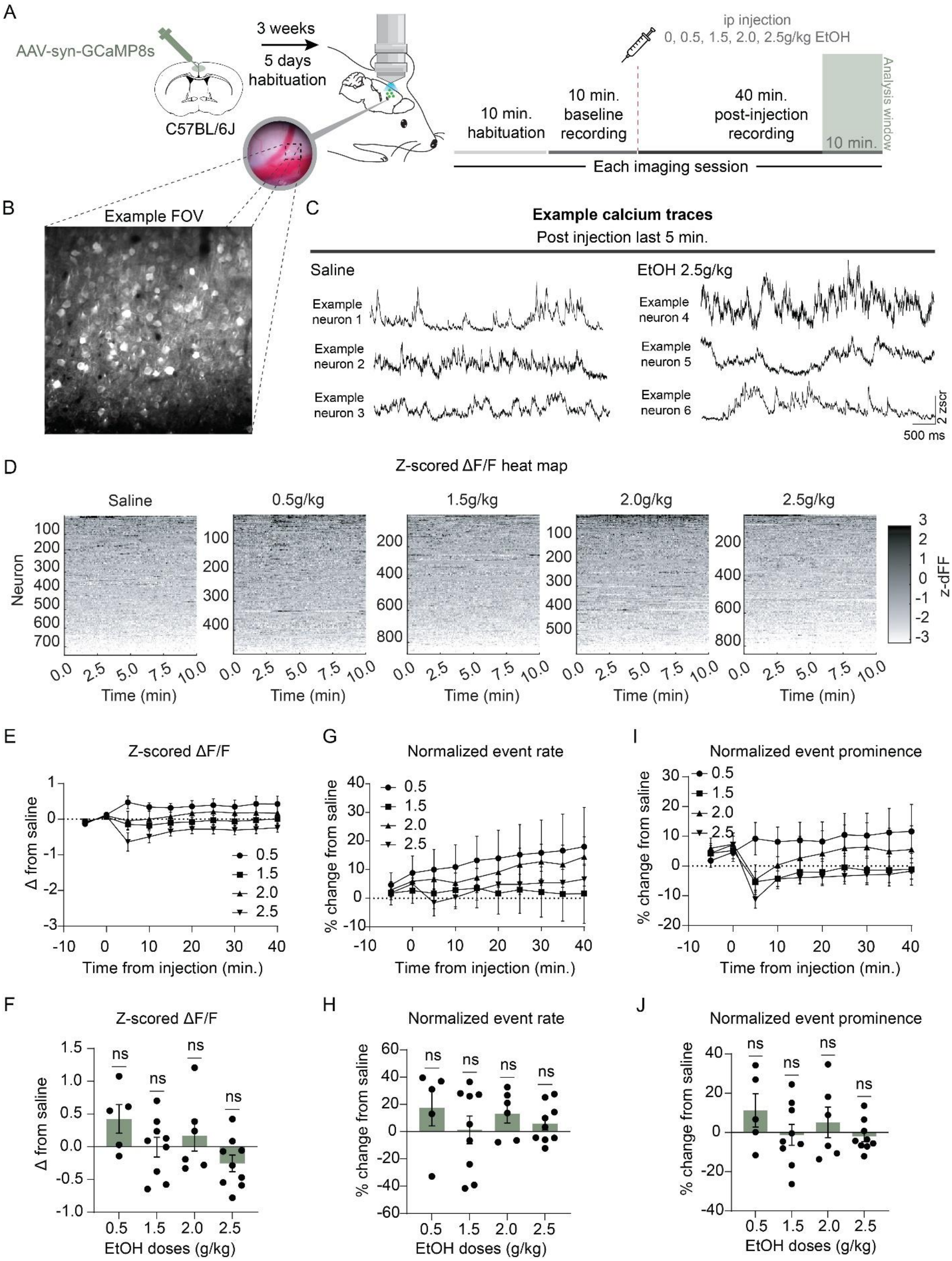
EtOH has a minimal effect on calcium activity of putative pyramidal neurons. (A) Experimental design. Adult C57BL/6J mice were injected with AAV-syn-GCaMP8s in the ACC. After three weeks of viral expression and five days of head fixation habituation, mice underwent two-photon imaging sessions consisting of a 10 min baseline followed by intraperitoneal injection of alcohol (0, 0.5, 1.5, 2.0, or 2.5 g/kg) and 40 min of post-injection recording. For all panels, n = 5 animals for 0.5g/kg, n = 9 for 1.5g/kg, n = 6 animals for 2.0g/kg, and n = 9 animals for 2.5g/kg (B) Example field of view (FOV) showing GCaMP-expressing ACC neurons (C) Representative calcium traces from example neurons during the final 5 min of the recording following saline or 2.5 g/kg alcohol administration. (D) Heat maps of z-scored ΔF/F activity from all recorded neurons during the final 10 min of each session across alcohol doses. Each row represents a neuron and each column represents time. Neurons are sorted by their mean activity. (E) Time course of neuronal activity following alcohol administration. The activity of all neurons recorded within individual mice for each dose was averaged together and the mean activity observed with saline administration was subtracted. Saline-adjusted mean z-scored ΔF/F calculated in 5 min bins is shown. (F) Saline-adjusted z-scored ΔF/F during the final 10 mins of the recording period. Each dot represents data from a single animal. Bars indicate mean ± SEM in all panels. No significant changes were observed at 0.5 g/kg (t = 1.94, df = 4, p = 0.12), 1.5 g/kg (t = 0.052, df = 8, p = 0.96), 2.0 g/kg (t = 0.71, df = 5, p = 0.51), or 2.5 g/kg alcohol (t = 2.01, df = 8, p = 0.08). All statistical tests were performed using a one sample t-test against zero. (G, H) Same as E and F, respectively, except for event rate. Event rates were expressed as percent change relative to saline. No significant changes were observed in H at 0.5 g/kg (t = 1.31 df = 4, p = 0.26), 1.5 g/kg (t = 0.13, df = 8, p = 0.90), 2.0 g/kg (t = 1.91, df = 5, p = 0.11), or 2.5 g/kg alcohol (t = 1.25, df = 8, p = 0.25). (I, J) Same as E and F, respectively, except for event prominence. No significant differences were detected in J at 0.5 g/kg (t = 1.33, df = 4, p = 0.25), 1.5 g/kg (t = 0.23, df = 8, p = 0.82), 2.0 g/kg (t = 0.66, df = 5, p = 0.54), or 2.5 g/kg alcohol (t = 0.77, df = 8, p = 0.46).

Visual inspection of single and population-level neuron activity recorded after saline and high-dose EtOH (2.5g/kg) administration did not show gross differences (Fig. 1C, D). We quantified neuronal activity in multiple ways to systematically assess acute alcohol effects. All metrics were expressed relative to saline recordings to account for non-specific changes in activity over the recording time. We first quantified the saline adjusted mean z-scored ΔF/F in 5-minute bins across EtOH doses. Overall, this analysis showed only minor changes in neuronal activity. There were minor transient changes in activity after the injection of 0.5g/kg and 2.5g/kg doses that recovered towards baseline by the end of the recording (Fig. 1E). As a result, we could not detect any statistical differences in activity recorded in the last 10 minutes of the session across the tested doses (Fig. 1F). In a complementary analysis, we identified individual calcium transients and quantified event frequency and prominence (i.e., amplitude relative to surrounding peaks) across alcohol conditions (Fig. 1G-J). We also did not observe any statistical differences in saline normalized event frequency and prominence in the last 10 minutes across doses.

Next, we evaluated EtOH effects on subgroups of neurons defined based on their baseline activity. We quantified activity observed before EtOH injections as the event rate of calcium transients and performed a quartile split to categorize neurons as low or high baseline activity. EtOH had a similar effect on both subpopulations across the tested doses (Fig. S1A), suggesting that any potential EtOH effects are independent of baseline activity levels. Together, these analyses show alcohol has no detectable effects on spontaneous ACC neuronal activity at a population level.

We reasoned that if EtOH modulates the activity of a subset of ACC neurons, this effect could be missed at the population level. Single neurons were categorized as showing increased or decreased activity with EtOH exposure relative to the population distribution of activity levels observed after saline injections (see Supplemental Methods). We found that ∼7% of neurons increased and a similar percentage decreased their activity at the highest tested dose (Fig. S1B-D), similar to the level of activity modulation observed in our recent work with voluntary EtOH consumption^29^. Despite these changes in a small subset of cells, most neurons showed no appreciable change in activity. These additional analyses further validate that acute alcohol has minimal effects on the activity of putative ACC PYR neurons.

### Acute alcohol decreases the activity of PV and SST expressing GABAergic interneurons

Our results thus far show minimal effects of acute alcohol on the in vivo activity of putative ACC PYR neurons. This result is perplexing given the well-established suppression of glutamatergic signaling and facilitation of GABAergic neurotransmission following acute alcohol. We reasoned this discrepancy may reflect a circuit-level homeostatic mechanism that maintains PYR neuron activity in vivo despite the disruptive effects of alcohol on synaptic communication and intrinsic excitability. To test this possibility, we determined how acute alcohol alters the activity of subtypes of ACC GABAergic interneurons. We first present results from PV and SST expressing neurons followed by data on VIP expressing cells.

We used Cre and Flp dependent viral payloads respectively in PV-Cre and SST-Flp transgenic mice to perform in vivo two-photon calcium imaging and to express GCaMP6s in these neuronal populations. Examining PV neuron activity in single cells and across the population showed a pronounced decrease in activity with exposure to 2.5g/kg EtOH compared to saline injections (Fig. 2A,B). We performed the same analyses as for Syn-GCaMP recordings above and found a significant reduction in the mean z-scored ΔF/F activity in the last 10 minutes of the imaging session for the 2.5g/kg dose while the other conditions did not significantly differ from saline (Fig. 2C). There was a trend in the effect of alcohol on reducing the average event rate (Fig. 2D), and EtOH significantly decreased event prominence in PV neurons at all tested doses except for 0.5g/kg (Fig. 2E). Together, these findings show that alcohol decreases the amplitude of calcium events of PV neurons and broadly inhibits PV activity at higher EtOH doses.

**Figure 2.**
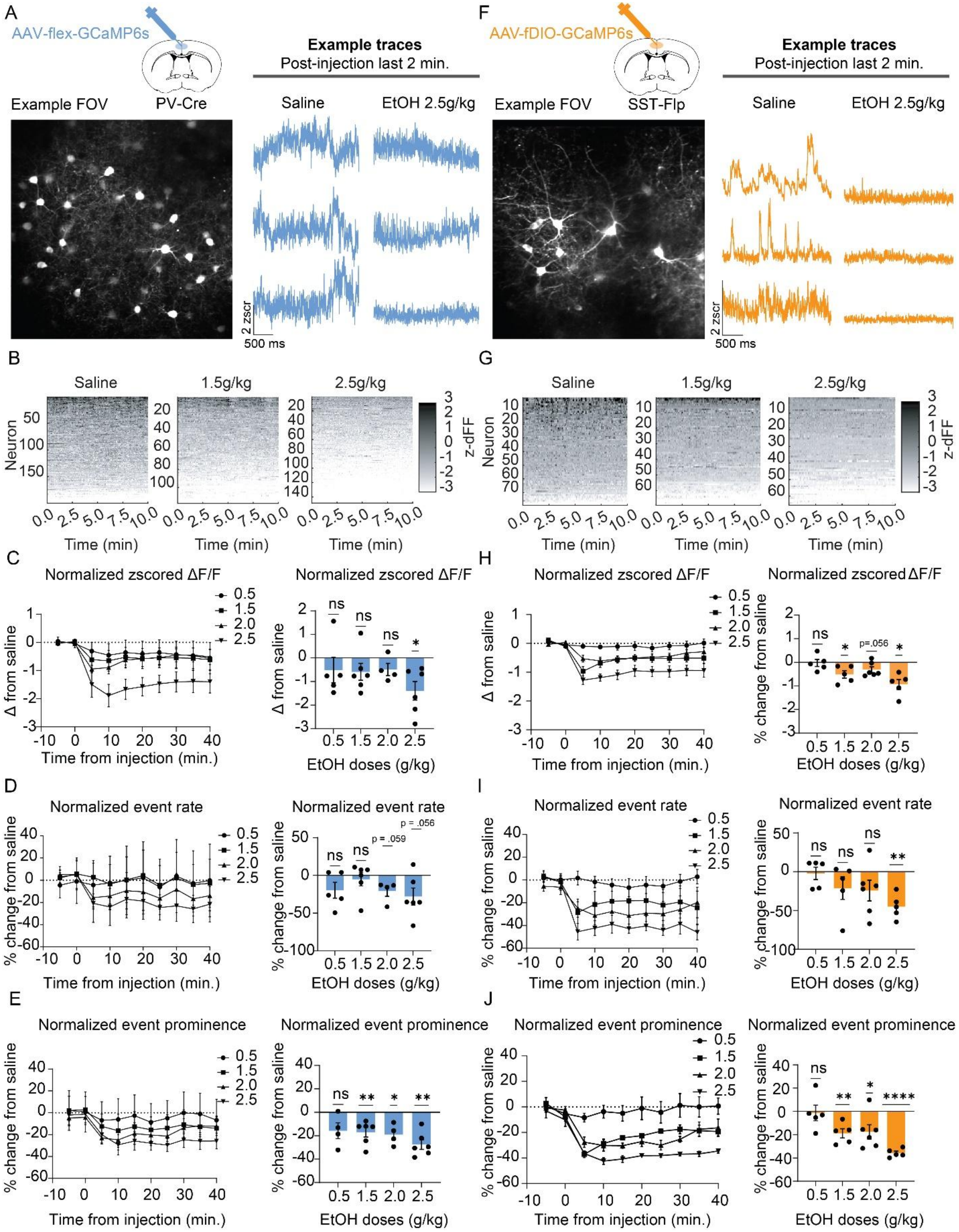
EtOH inhibits the activity of parvalbumin and somatostatin-expressing interneurons. (A) Two photon calcium imaging of PV interneurons. PV-Cre mice expressing AAV-flex-GCaMP6s were imaged in the ACC. Example field of view and representative calcium traces from three example neurons towards the end of the recording following saline or 2.5 g/kg alcohol administration are shown. (B) Population activity of PV interneurons across alcohol doses. Heat maps show z scored ΔF/F activity from all recorded neurons during the final 10 min of the recording period for saline (0 g/kg), 1.5 g/kg, and 2.5 g/kg alcohol. Each row represents a single neuron. (C) Left, saline-adjusted z scored ΔF/F across 5 min time bins plotted relative to injection time. Right, activity during the final 10 mins of the recording. A significant decrease in PV interneuron activity was observed at 2.5 g/kg alcohol (t = 3.50, df = 5, p = 0.0174), whereas no significant changes were observed at 0.5 g/kg (t = 0.96, df = 4, p = 0.3915), 1.5 g/kg (t = 1.64, df = 5, p = 0.1627), or 2.0 g/kg alcohol (t = 1.86, df = 3, p = 0.1600). All statistical tests were performed using a one sample t test against zero. n = 5 animals for 0.5g/kg, n = 6 animals for 1.5g/kg, n = 4 animals for 2.0g/kg, and n = 6 animals for 2.5g/kg for all PV experiments. (D) Left, percent change in event rate across doses relative to saline. Right, quantification during the final 10 mins of the recording period. There was a trend in the effect of alcohol on event rate at 2.0 g/kg (t = 2.98, df = 3, p = 0.059) and 2.5 g/kg (t = 2.47, df = 5, p = 0.056). Lower doses were not significant: 0.5 g/kg (t = 1.54, df = 4, p = 0.1990), 1.5 g/kg (t = 1.21, df = 5, p = 0.2822). (E) Left, percent change in event prominence across time relative to saline. Right, quantification during the final recording period. Event prominence was significantly reduced at 1.5 g/kg (t = 4.07, df = 5, p = 0.0097), 2.0 g/kg (t = 4.21, df = 3, p = 0.0245), and 2.5 g/kg alcohol (t = 6.73, df = 5, p = 0.0011), whereas 0.5 g/kg alcohol was not significant (t = 1.05, df = 4, p = 0.3546). (F) Same as A, except SST-Flp mice expressing AAV-fDIO-GCaMP6s were imaged in the ACC. (G) Same as B, except activity of SST interneurons across alcohol doses is shown. (H) Left, saline adjusted z scored ΔF/F across 5 min time bins after injection. Right, mean activity during the final 10 mins of the recording period. SST activity was significantly reduced at 1.5 g/kg (t = 3.23, df = 4, p = 0.032) and 2.5 g/kg alcohol (t = 4.46, df = 4, p = 0.011). 0.5g/kg (t = 0.20, df = 4, p = 0.8536) was not significant, while there was a trend with 2.0g/kg (t=2.48, df = 5, p = 0.056). n = 5 animals for 0,5, 1.5, and 2.5g/kg, and n = 6 animals for 2.0g/kg for all SST experiments. (I) Left, percent change in event rate across EtOH doses. Right, activity in the last 10 mins of the recording. Event rate was significantly reduced at 2.5 g/kg alcohol (t = 6.40, df = 4, p = 0.0031), whereas no significant changes were observed at 0.5 g/kg (t = 0.28, df = 4, p = 0.7931), 1.5 g/kg (t = 1.44, df = 4, p = 0.2234), or 2.0 g/kg alcohol (t = 1.82, df = 5, p = 0.1286). (J) Same as I, except for event prominence, which was significantly reduced at 1.5 g/kg (t = 4.75, df = 4, p = 0.009), 2.0 g/kg (t = 2.86, df = 5, p = 0.0356), and 2.5 g/kg alcohol (t = 22.15, df = 4, p < 0.0001), whereas 0.5 g/kg alcohol was not significant (t = 0.20, df = 4, p = 0.8546).

We similarly assessed the effect of alcohol on the activity of SST neurons in SST-Flp animals expressing viral GCaMP6s (Fig. 2F). Visual inspection of single neuron and population SST activity suggested alcohol-induced suppression of activity (Fig. 2F, G). Average z-scored ΔF/F activity during the last 10 minutes of the imaging session was reduced for 1.5g/kg and 2.5g/kg EtOH doses (Fig 2H). Moreover, EtOH significantly reduced SST event rate at 2.5g/kg and event prominence at 1.5g/kg, 2.0g/kg, and 2.5g/ (Fig 2I, J). These results suggest that alcohol reduces the activity of SST neurons.

Our results show that alcohol has a significant suppressive effect on the activity of two major classes of cortical interneurons. Alcohol facilitates GABAergic neurotransmission in the PFC in ex vivo brain slices^35^ yet we observed little effect of alcohol on in vivo PYR neuron activity. Hence, we interpret the observed suppression of inhibitory neuron activity as reflecting an in vivo homeostatic mechanism that scales down inhibitory activity to maintain proper excitation/inhibition (E/I) balance and, as a result, spontaneous PYR neuron activity.

### Acute alcohol increases the synchronized activity of VIP interneurons but not of other neuron subtypes

Finally, we assessed the effect of alcohol on VIP neuron activity. We first performed experiments in acute ex vivo brain slices to determine the impact of EtOH on the intrinsic properties of these cells. VIP-Cre mice were crossed with the L10a-eGFP reporter line to visually identify VIP neurons for patch clamp recordings. Bath superfusion of 20mM EtOH did not have a significant impact on any of the tested metrics, including the resting membrane potential, rheobase, or input-output function (Fig. S2A-C). We then evaluated the impact of EtOH on VIP neurons in vivo using two-photon calcium imaging (Fig. S3A). In contrast to the results from ex vivo brain slices, single neuron examples showed decreased VIP neuron activity with exposure to 2.5g/kg EtOH (Fig. S3B). Across the recorded population, alcohol significantly decreased average z-scored ΔF/F during the last 10 minutes of the imaging session at 2.5g/kg but not at other doses (Fig. S3C). We also observed a significant suppression VIP neuron event rate at 1.5g/kg and 2.5g/kg and event prominence at 2.5g/kg (Fig. S2D). Interestingly, we observed an increase in VIP neuron activity at the low dose of 0.5g/kg (Fig. S3E). These results suggest that alcohol overall suppresses in vivo VIP neuron activity at high doses.

VIP interneurons are electrically coupled via gap junctions^36^, which synchronizes their activity and facilitates disinhibitory control of cortical circuits. We assessed how alcohol alters the extent to which VIP and other ACC neurons synchronize their activity patterns. To estimate synchronized activation of VIP neurons as a population, we computed and averaged together the pairwise Pearson correlations between z-scored ΔF/F traces for all unique pairs of neurons in each recording session (Fig. 3A). In a subset of mice, we longitudinally tracked the same neurons over days of EtOH dosage to determine how EtOH exposure reorganizes network-level interactions for individual VIP cells. Pairwise correlations computed in the last 10 minutes of the recording showed increased synchronized activity under alcohol conditions as compared to saline for the 2.0 and 2.5g/kg doses (Fig. 3B). Next, we analyzed pairwise correlations from data presented in Fig. S2, in which unique sets of VIP neurons were recorded across alcohol doses. To account for baseline differences in activity synchronization between recording sessions, we determined how pairwise correlations changed over time after saline or EtOH injections relative to correlations observed before the injection. When considering all unique VIP pairs recorded across animals, there was a rightward shift in the distribution of Δcorrelation values (post – pre injection) for the 2.5g/kg dose as compared to 1.5g/kg or saline (Fig. 3C). There was no difference in correlations between saline and lower EtOH doses, while higher doses of 2.0 and 2.5g/kg led to a significant increase in activity synchronization (Fig. 3D-E). On the other hand, alcohol had minimal effects on pairwise correlations of other neuron subtypes (Fig. S3). This suggests that alcohol specifically increases the coordinated activity of VIP interneurons, but not of other cell types in the ACC.

**Figure 3.**
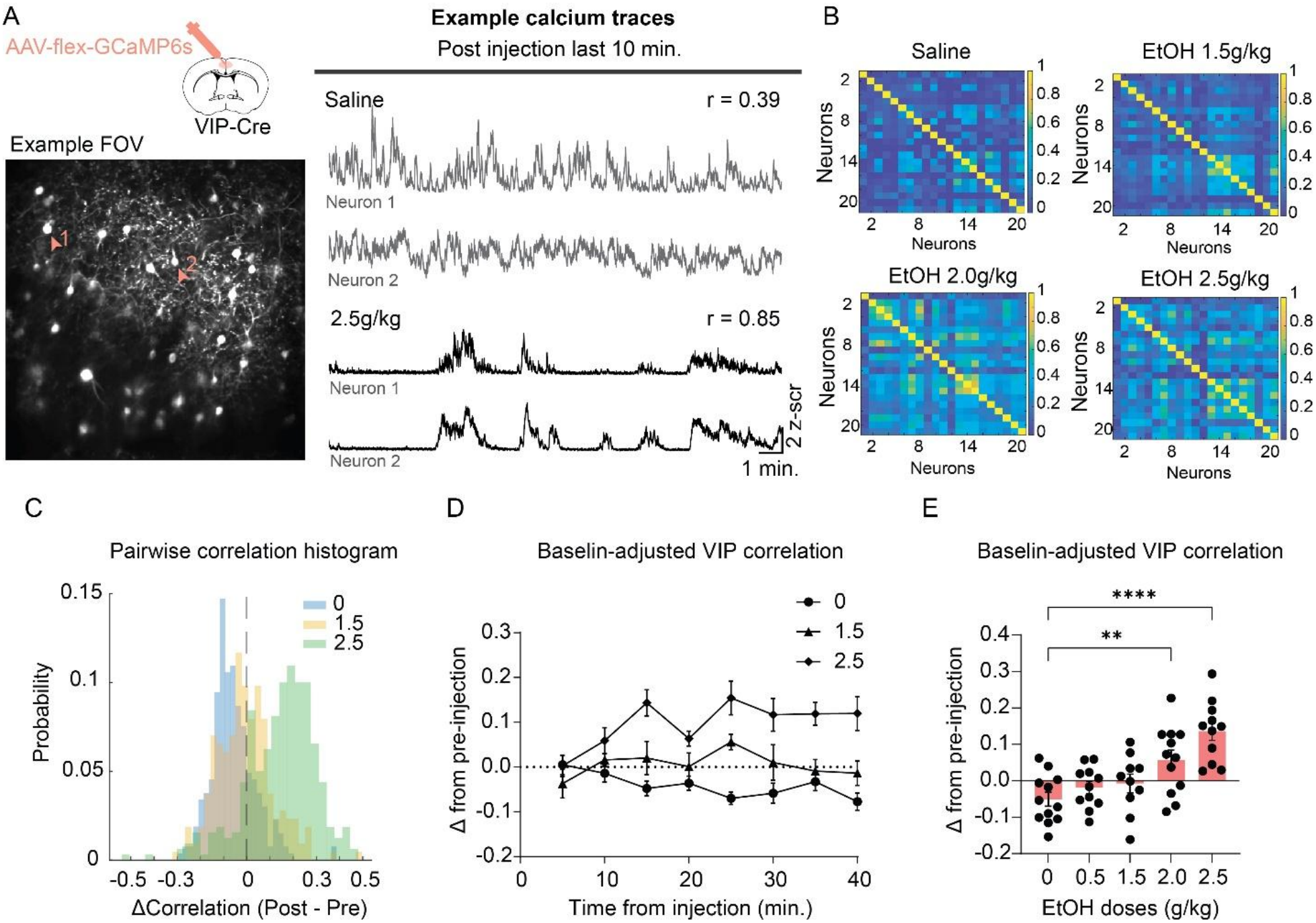
EtOH increases the coordinated activity of VIP neurons. (A) VIP-Cre mice were injected with AAV-flex-GCaMP6s to express the calcium indicator selectively in VIP neurons. An example field of view is shown along with representative calcium traces from two example neurons during the last 10 min of the session after saline or 2.5 g/kg alcohol administration. (B) Pairwise correlation matrices calculated from z scored ΔF/F signals from the last 10 min. of the imaging session for individual neurons during saline and EtOH exposure. Color intensity represents the strength of pairwise correlation between neurons. n = 21 neurons tracked over days from 1 mouse. (C) EtOH shifts the distribution of pairwise correlations among VIP interneurons. Histograms show the change in pairwise correlation coefficients (ΔCorrelation; last 10 min. post-injection minus pre-injection) for all neuron pairs following saline, 1.5 g/kg alcohol, and 2.5 g/kg alcohol administration. Positive and negative values respectively indicate increased or decreased synchronization relative to the pre-injection period. n = 12 animals for saline and 2.0g/kg, n = 11 animals for 0.5g/kg and 2.5g/kg, and n = 10 animals for 1.5g/kg in panels C-E. (D) Time course of alcohol-induced changes in VIP interneuron correlations. Mean change in pairwise correlation across animals (Δ from pre-injection baseline) among VIP interneurons measured following saline or alcohol administration (1.5–2.5 g/kg). Data are presented as mean ± SEM. (E) Dose-dependent increase in VIP interneuron correlations following EtOH administration. Average change in pairwise correlation during the final 10 min of the imaging session following saline or alcohol administration (0.5–2.5 g/kg). Alcohol increased coordinated activity among VIP interneurons, with significant increases observed at 2.0 and 2.5 g/kg compared with saline (Mixed-effects model with Šídák’s multiple comparisons test; F (4.000, 41.09) = 10.93, P < 0.0001; 0.5/kg: p = 0.7775, 1.5g/kg: 0.5805, 2.0g/kg: **p = 0.0045, 2.5g/kg: ***p < 0.0001). Each point represents the mean of all unique pairwise correlations from individual animals; bars indicate mean ± SEM.

Next, we tested how mimicking alcohol effects on VIP neuron synchronization affects ACC neuron activity. We took advantage of optogenetic stimulation, which synchronously activates the targeted neuronal population^37^, to mimic the observed alcohol-induced VIP neuron synchronization. We virally expressed a Cre-dependent ChR2-mCherry and syn-GCaMP8m in VIP-Cre mice (Fig. S5A). We performed two-photon calcium imaging to determine how full-field photostimulation (40ms, 470nm) of VIP neurons impacts activity at single cell and population levels. Examining example single neuron traces showed that VIP neuron photostimulation produced a time-locked, transient increase in activity (Fig. S5B). We identified significantly modulated neurons by comparing activity before and after photostimulation. VIP neuron photostimulation produced both excitation and inhibition of individual neurons (Fig. S5C), although more neurons were excited than inhibited (Fig. S5D). This result is similar to a previous report in the frontal cortex showing direct inhibition of PYRs by VIP neurons^38^. To determine the population-level effect of synchronous activation of VIP neurons, we averaged the activity of all simultaneously recorded neurons and found that photostimulation facilitated ACC neuron activity at a population level (Fig. S5E, F). These findings are consistent with previous studies demonstrating a disinhibitory role for cortical VIP neurons^39^. Taken together, our findings suggest that EtOH-induced VIP neuron synchronization facilitates disinhibition of PYR neurons.

### Muscarinic cholinergic receptor antagonism prevents alcohol-induced increase in VIP neuron synchronization

VIP interneurons receive strong cholinergic neuromodulation^40-42^. We speculated that cholinergic signaling may contribute to the effect of alcohol on increased VIP neuron pairwise correlation. We tested how systemic administration of mecamylamine or scopolamine, which respectively antagonize nicotinic and muscarinic receptors, impacts alcohol-induced synchronization of VIP neuron activity. Mice were pre-administered with 2mg/kg of the antagonist 30 minutes before head-fixation (Fig. 4A). We acquired a 10-minute baseline recording before injecting mice with 2g/kg EtOH. We choose this dose because we reasoned that the moderate increase in VIP neuron synchronization observed at 2g/kg will improve our sensitivity to detect an effect of muscarinic antagonism on this VIP neuron property. These recordings were compared to data from mice that received only an EtOH injection. We first quantified the effect of scopolamine on alcohol-induced activity changes. We expressed VIP neuron activity metrics relative to the data observed with alcohol injection alone to capture additional changes in activity with muscarinic antagonism. Examining VIP neuron activity metrics over time after EtOH injection showed that scopolamine transiently potentiates alcohol-induced suppression of VIP neuron activity and has minimal effects 30 minutes after alcohol administration (Fig. S6), the time window in which all subsequent analyses were conducted.

**Figure 4.**
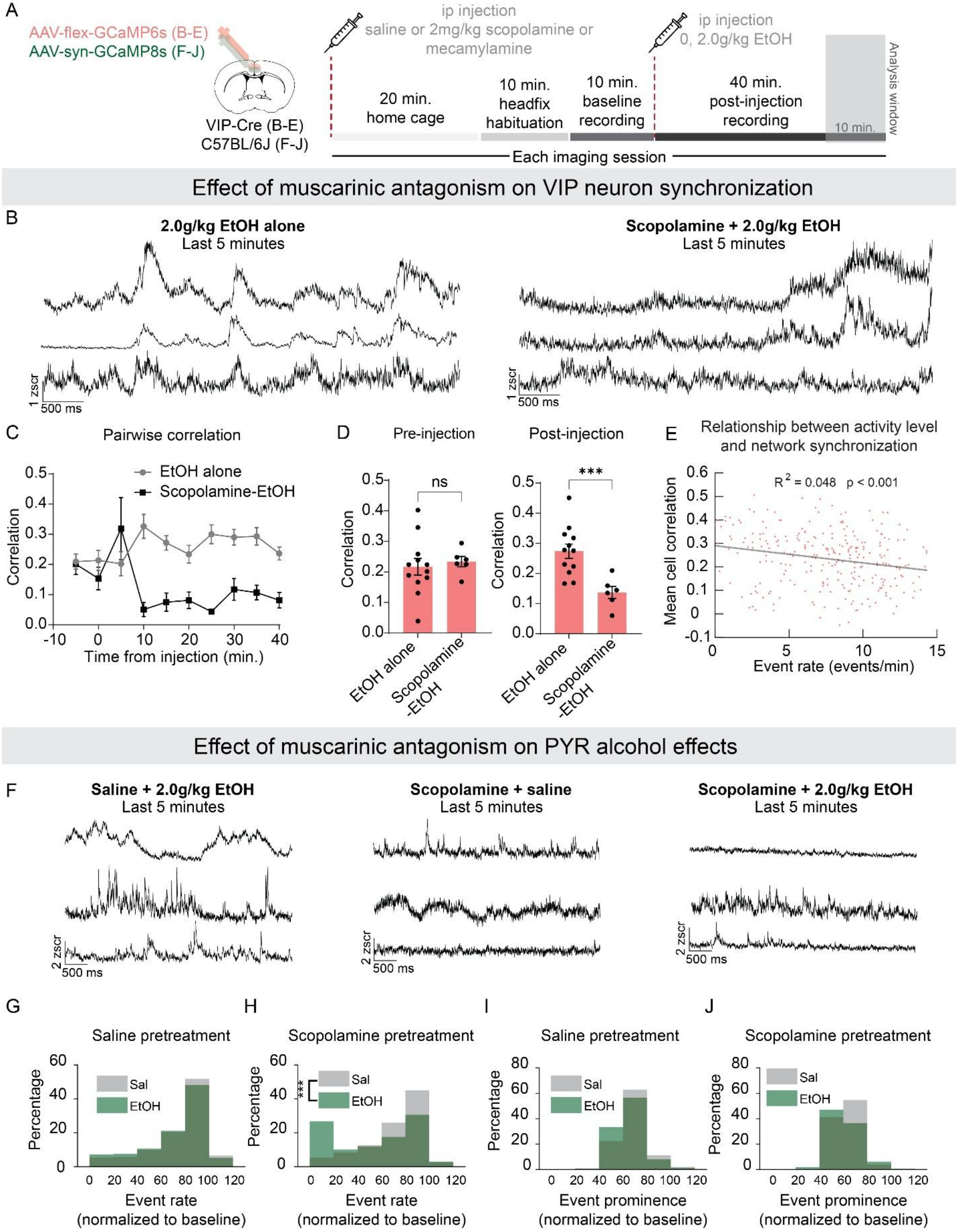
Muscarinic antagonism with scopolamine abolishes EtOH-induced VIP neuron synchronization and suppresses PYR neuron activity. (A) Experimental design for pharmacological manipulation of muscarinic signaling. VIP-Cre mice expressing AAV-flex-GCaMP6s (B-E) or C57BL/6J mice expressing AAV-syn-GCaMP8s (F-J) underwent two-photon calcium imaging. Mice were pretreated with vehicle or scopolamine 30 minutes before baseline recording. Mice were then ip injected with saline or 2.0g/kg of alcohol and recorded for 40 minutes. (B) Representative calcium activity traces from example VIP interneurons during alcohol exposure with or without muscarinic antagonism. Final 5 min of the recording period is shown. (C) Pairwise correlation of VIP interneuron activity across time following alcohol administration with or without scopolamine pre-treatment. Mean pairwise correlations were calculated in 5 min bins. (D) Left, mean pairwise correlations among VIP interneurons during the pre-injection baseline period for alcohol-alone and scopolamine-plus-alcohol groups. Baseline correlations did not differ between groups (unpaired Welch’s t-test, t = 0.0535, df = 15.90, p = 0.60). Right, mean pairwise correlations during the final 10 min of the recording period following alcohol administration. Scopolamine pre-treatment significantly reduced alcohol-induced increase in pairwise correlation compared with alcohol alone (unpaired Welch’s t-test, t = 4.384, df = 15.19, p = 0.0005). Each point represents an individual animal and bars indicate mean ± SEM. n = 12 animals for alcohol-alone group, n = 6 animals for scopolamine-pretreatment group (E) Relationship between VIP pairwise correlations and calcium activity event rate. Linear regression analysis was performed between average pairwise correlation and calcium event rate across saline sessions (R^2^ = 0.048, p = 0.0003; n = 11 animals). (F) Example calcium traces from putative PYR neurons across conditions for the last 5 min. of the session. (G) Mice were pretreated with saline. Histogram shows distribution of normalized event rate observed following saline and EtOH injections (β = 0.012, t = 0.80, p = 0.42; Sal, n = 503 neurons from 5 mice; EtOH, n = 964 mice from 9 mice). (H) Same as G, except with scopolamine pre-treatment. Alcohol suppresses PYR activity with scopolamine pre-treatment (β = -0.15, t = -12.94, p < 0.001; Sal, n = 996 neurons from 9 mice; EtOH, n = 951 neurons from 9 mice). (I) Distribution of normalized event prominence after saline and EtOH injections; mice were pretreated with saline (β = -0.03, t = -4.44, p < 0.001; Sal, n = 503 neurons from 5 mice; EtOH, n = 964 mice from 9 mice). (J) Same as I, except for scopolamine pre-treatment (β = -0.014, t = -2.64, p < 0.01; Sal, n = 996 neurons from 9 mice; EtOH, n = 951 neurons from 9 mice). Statistical testing in G-J performed with linear mixed effect models with saline and EtOH conditions as fixed effects and animals as random intercepts to account for nested repeated measurements.

Next, we examined the effect of scopolamine on alcohol-induced increase in VIP neuron synchronization. Interestingly, we found that scopolamine significantly decreased the coordinated activity of VIP neurons following alcohol exposure while having no effect before the EtOH injection (Fig. 4C-D). Pairwise correlations during the last 10 minutes after 2g/kg EtOH exposure were significantly lower with scopolamine pretreatment as compared to the control condition (Fig. 4D). Pairwise correlations are sensitive to changes in activity level. Although This raises the possibility that the observed reduction in VIP neuron synchronization reflects the moderate reduction in VIP neuron activity with scopolamine pretreatment (Fig. S6A-F). To address this point, we determined how network coupling for individual neurons relates to activity levels under baseline conditions. There was a weak, negative correlation between neuronal event rate and mean pairwise correlation (Fig. 4E), suggesting that scopolamine’s effect on VIP activity levels is unlikely to explain the observed reduction in alcohol-induced synchronization of VIP neuron activity.

We also assessed the effect of the broad-spectrum nicotinic receptor antagonist mecamylamine (MEC) on VIP neuron activity and synchronization. Compared to control conditions, MEC had no significant effect on alcohol-induced changes in VIP neuron activity (Fig. S7A-F). MEC non-specifically decreased VIP neuron synchronization and reduced pairwise correlations both before and after EtOH injection (Fig. S7G, H). Taken together, these results show that cholinergic signaling regulates ACC VIP network dynamics, and that muscarinic receptors may specifically mediate alcohol-related effects on VIP neuron synchronization.

### Muscarinic antagonism unveils alcohol-induced suppression of PYR activity

Muscarinic antagonism suppresses alcohol-induced increase in VIP neuron synchronization, providing an opportunity to test how this VIP network property contributes to PYR alcohol effects. Mice were pre-treated with either saline or scopolamine and received a second injection of either saline or 2g/kg EtOH 40 minutes later (Fig. 4A). Examining example activity traces from single neurons showed a heterogenous effect of scopolamine on PYR EtOH responses (Fig. 4F). We further explored how muscarinic antagonism impacts PYR EtOH responses by combining single neuron recordings across mice. For each neuron, we normalized the event rate observed in the last 10 minutes after EtOH injection by the event rate observed 10 minutes before EtOH was injected. There was no difference in the neuronal distribution of normalized event rates between saline and EtOH conditions when mice were pre-treated with saline (Fig. 4G), like what we observed before (Fig. 1). In contrast, EtOH produced a significant leftward shift in the distribution of normalized event rates (compared to saline) when mice were pre-treated with scopolamine (Fig. 4H). We also found a small reduction in the baseline normalized prominence of detected calcium events under both saline and scopolamine pre-treatment conditions (Fig. 4I,J). Together, these results show that reducing alcohol-induced synchronization of VIP neuron activity unveils a suppressive effect of alcohol in putative ACC PYR neurons.

### Alcohol reduces PYR neuron activity in mice with chronic alcohol exposure

Long-term alcohol exposure alters synaptic plasticity in the prefrontal cortex, which may modulate PYR neuron EtOH responses and contribute to cognitive deficits associated with repeated drinking^6, 8^. We tested how chronic alcohol exposure regulates PYR resilience to acute alcohol effects we observed in alcohol naïve mice. We used a well-established, two-bottle choice voluntary drinking paradigm to expose mice to alcohol before imaging experiments. Briefly, mice were allowed access to a bottle containing 20% EtOH and a bottle containing water on alternating days of the week, with water available ad libitum. Bottles were weighed daily, and mice were allowed to consume alcohol for 7 weeks. On average, mice consumed ∼14 ± 3.7g/kg of EtOH (daily average ± SEM). After the 2BC procedure, mice were imaged under the 2P microscope as described in previous experiments (Fig. 5A). Example traces from single PYR neurons and population level heatmaps of z-scored ΔF/F activity suggested a suppression of activity in these mice following 2.5g/kg EtOH administration, but not saline (Fig. 5B, C). In alcohol naïve mice, EtOH injection had no effect on the prominence of calcium events compared to saline. We also found no effect of EtOH on calcium event rates stratified by their prominence. These findings are qualitatively similar to our previous analyses showing no major effect of EtOH on PYR activity metrics (Fig. 1). In contrast to these results, in mice with homecage alcohol exposure, EtOH injection decreased event prominence compared to saline (Fig. 6F). We also observed an increase in the rate of low prominence calcium events concomitant with a decrease in the rate for high prominence calcium events (Fig. 5G). This suggests that alcohol history disrupts circuit resiliency mechanisms that mitigate acute alcohol-induced changes in PYR neuron activity.

**Figure 5.**
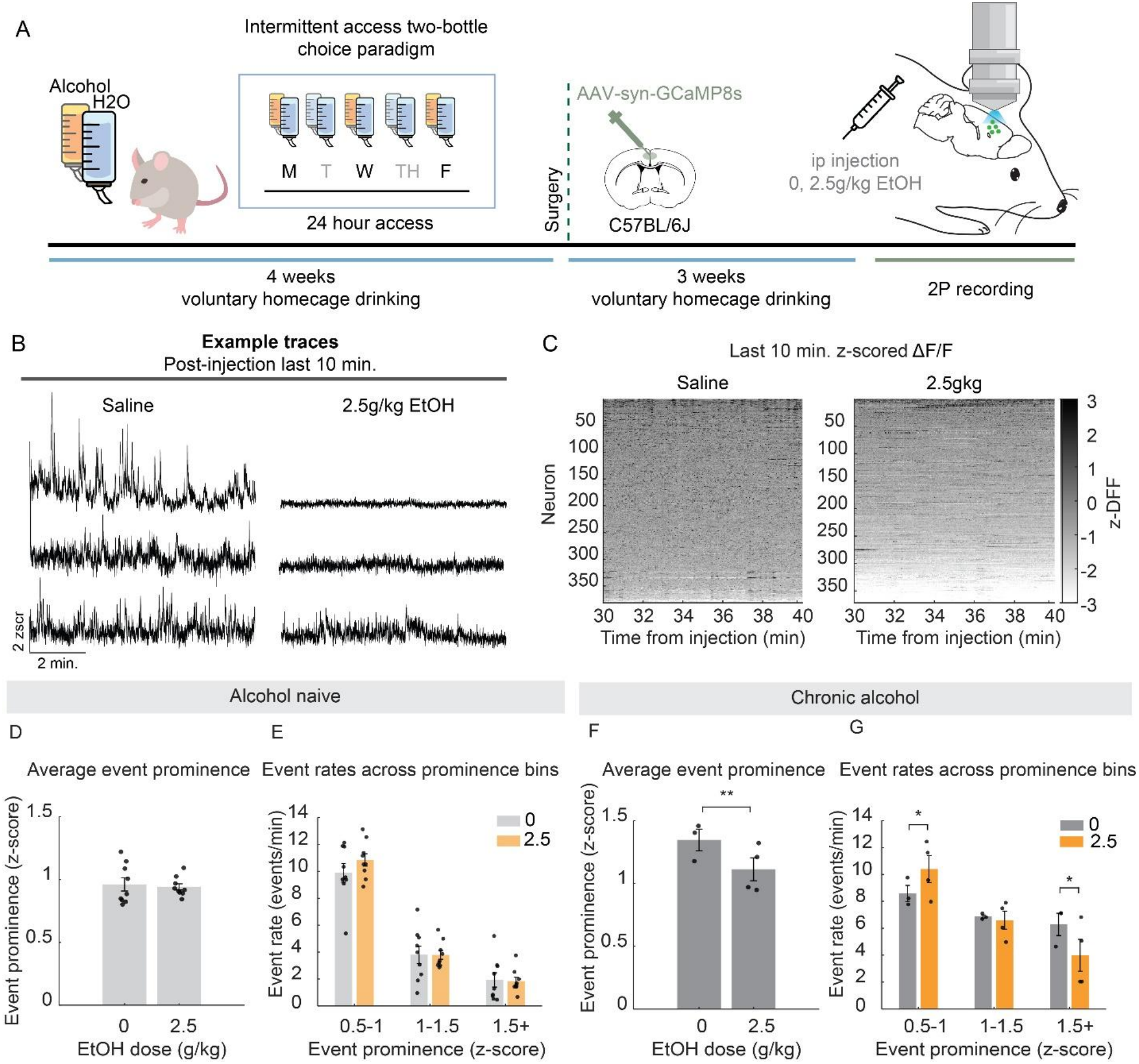
Acute alcohol suppresses the activity of putative ACC pyramidal neurons in mice with prior repeated alcohol exposure. (A) Experimental timeline. Mice were given 24-hour access to a bottle containing 20% EtOH and a bottle containing water on Monday, Wednesday, and Fridays. After 4 weeks of voluntary home cage drinking, animals underwent chronic window and viral injection surgery. Following surgery, animals were given 3 additional weeks of home cage drinking before 2P imaging. All imaging sessions included a 10 min. baseline recording followed by an ip injection of saline or 2.5g/kg of EtOH and 40 min. of post injection recording. (B) Example calcium traces between saline and 2.5g/kg EtOH from the last 2 min. of the session. (C) Example heat maps of z-scored ΔF/F for last 10 min for saline (n = 381 cells) or 2.5g/kg EtOH (n = 371 cells) (D) Effect of alcohol on average event prominence of putative PYR neurons in alcohol naïve mice. A linear mixed-effects model revealed no significant effect of alcohol on mean event prominence at 2.5g/kg relative to saline (β = -0.020, t = -0.474, df = 16, p=0.0642 from n = 9 animals). Each point represents an individual animal and bars indicate mean ± SEM. (E) Effect of alcohol on average event rate for low (0.5-1), medium (1-1.5), and high (1.5+) prominence calcium events for alcohol naïve mice. A linear mixed-effects models revealed no significant effect of 2.5 g/kg alcohol relative to saline on event rates for low-prominence events (0.5–1; β = 0.96, t = 1.19, df = 16, p = 0.251), medium-prominence events (1–1.5; β = −0.012, t = −0.02, df = 16, p = 0.982), or high-prominence events (1.5+; β = −0.10, t = −0.28, df = 16, p = 0.780. (F) Effect of alcohol on average event prominence of putative PYR neurons in chronic alcohol mice. A linear mixed-effects model revealed a significant reduction in post-injection mean event prominence at 2.5 g/kg relative to saline (β = −0.289, t = −4.37, df = 5, p = 0.007 from n = 4 animals). (G). Same as E, but for chronic alcohol mice. A linear mixed-effects models showed that alcohol increased event rates for events with low prominence (β = 2.36, t = 2.84, df = 5, p = 0.036) and decreased event rates for events with high prominence (β = −2.96, t = −3.11, df = 5, p = 0.027) relative to saline. No significant dose effect was observed for events with medium prominence (β = −0.27, t = −0.34, df = 5, p = 0.750). Each model included n = 4 animals.

## Discussion

Alcohol has typically been characterized as a substance that supresses cortical activity through its widespread effects on glutamatergic and GABAergic signaling^21-24^. In the current study, we determined how acute alcohol exposure alters the activity of distinct neuronal subtypes within the anterior cingulate cortex (ACC) of awake mice. We found that injected alcohol, on average, produced minimal changes in the spontaneous activity of alcohol naïve ACC neurons, even at the highest tested dose of 2.5g/kg, which translates to roughly 0.30% blood alcohol content (BAC; Fig. 1E-J). These current findings broadly mirror recent work from our and other labs showing that alcohol exposure has minimal to no major effect on PYR activity^28, 29^. Previous work has largely examined the effects of alcohol in reduced preparations, such as neuronal cultures or acute brain slices, where long-range inputs and neuromodulatory influences are disrupted. In contrast, the intact brain maintains ongoing network activity and compensatory interactions between excitatory and inhibitory circuits which may together buffer against alcohol-induced suppression.

### Impact of alcohol on excitatory and inhibitory ACC activity

Alcohol is thought to suppress neuronal activity by facilitating GABA receptor signaling and reducing NMDA receptor-mediated EPSCs ^21, 23, 24^. In our current study, we show that alcohol significantly decreased the in vivo activity of all three major GABAergic interneuron subtypes: PV, SST, and VIP-expressing neurons (Fig. 2C-J, S3C-H). Our data suggests the intriguing possibility that in the intact, awake brain, local GABAergic interneurons adjust their inhibitory output onto PYR neurons to counter the facilitatory effects of alcohol at GABA receptors. In further support of this, Li et al. (2021) found that alcohol increased the in vivo activity of PYR neurons and inhibited the activity of SST interneurons in the prelimbic cortex^27^. Although we did not observe alcohol-induced increase in ACC PYR activity, we similarly found a general reduction in SST interneuron activity (Fig. 2H-J), suggesting that alcohol suppression of in vivo inhibitory activity may be a common motif across frontal cortical circuits. In contrast to in vivo results, Li et al. found no effect of alcohol on the excitability of either neuron subtypes ex vivo. Similarly, while we found no detectable effect of alcohol on VIP neurons in ex vivo brain slices (Fig. S2 A-C), it caused a moderate reduction in the in vivo activity of this celltype (Fig. S3 C-H). Together, these findings suggest that the effect of alcohol on cortical circuits may differ between intact and reduced systems.

A recent study by Bryant et al. (2025) compared the effect of local alcohol exposure in the dorsal medial prefrontal cortex using ex vivo and in vivo electrophysiology^43^. While alcohol increased local inhibitory post-synaptic currents in brain slices, local alcohol infusion directly into the cortex during in vivo electrophysiology recordings showed an initial decrease followed by an increase in neuronal activity. We could not reliably detect such biphasic alcohol effects in our data, which may reflect the different routes of alcohol administration (i.p. vs. local infusion). Notwithstanding differences in brain regions and administration routes, our findings together with this recent work show that alcohol effects on cortical neurons may be highly dependent on the brain state. Indeed, Morningstar et al. (2020) showed that acute alcohol significantly decreased neural activity in anesthetized animals but not in awake animals^28^, indicating that the awake, intact brain may recruit compensatory mechanisms that help maintain cortical output following alcohol exposure.

### Alcohol modulation of VIP neuron synchronization and role of muscarinic signaling

Interestingly, alcohol selectively increased synchronized activity among VIP neurons (Fig. 3D-E)

—an effect not observed in other interneuron subtypes (Fig. S4A-F). A potential functional consequence of VIP neuron synchronization is enhanced temporal summation of VIP neuron inhibition by SST neurons, which may facilitate disinhibition of PYR neuron activity^39^. Indeed, we found that mimicking alcohol-induced VIP neuron synchronization with optogenetics led to robust disinhibition PYRs as a population (Fig. S5E, F). Since alcohol’s effects on GABA and NMDA receptors may generally suppress cortical excitability, enhanced VIP synchrony and resulting disinhibition may act as a compensatory process that helps stabilize PYR neuron activity in the ACC. Consistent with this idea, we found that SST neuron event rate significantly decreased at 2.5g/kg, a dose at which we also observed pronounced increase in VIP neuron correlation (Fig. 2H-J). These results highlight the importance of considering cell-type specificity as well as network level effects when assessing how alcohol and other drugs alter cortical dynamics.

Previous work has demonstrated marked functional heterogeneity among ACC VIP neurons, with stable population-level responses despite rapidly changing stimulus selectivity at the single-neuron level, highlighting the importance of considering VIP neuron activity at the population level^44^. Our results identify ACC cholinergic signaling as a key determinant of population-level interactions between VIP neurons, especially as it pertains to ACC alcohol effects. The ACC receives dense neuromodulatory input from the nucleus basalis of Meynert (NBM) in the basal forebrain, a major source of cortical ACh projections^26^. VIP interneurons receive extensive neuromodulatory input and express both nACh and mACh receptors^40, 42, 45^. Systemic administration of mACh receptor antagonist scopolamine reduced the alcohol-induced increase in VIP neuron synchrony (Fig. 4C,D). Notably, scopolamine did not alter VIP interneuron pairwise correlation during the pre-injection period when animals were not exposed to alcohol, and its effect on reducing synchrony emerged only after alcohol administration (Fig. 4C,D). There was a trend in the effect of nACh receptor antagonist mecamylamine on reducing VIP neuron correlation during the pre-injection and last 10 minutes of the post-injection period (Fig. S7G,H). Our data suggests that alcohol’s effects on cholinergic signaling regulates VIP neuron network dynamics. Previous studies have shown that ACh activation excites VIP neurons in the hippocampus and that activation of nACh receptors can disinhibit PYR neurons in the auditory cortex^40, 42^. We add to these findings by providing evidence that cholinergic modulation of VIP neuron synchronization regulates PYR alcohol effects. In addition to preventing an alcohol-induced increase in VIP neuron synchronization, scopolamine treatment revealed a suppressive effect of alcohol on the activity of ACC PYRs. Together, these findings suggest that alcohol may enhance ACh signaling within the ACC, with subsequent increase in coordination among VIP interneurons driving increased disinhibition of PYR neurons. An alternative interpretation is that scopolamine independently regulates VIP neuron synchronization and PYR neuron alcohol effects, a possibility that requires further study.

### Impact of repeated drinking on ACC neurophysiological responses to alcohol

We further assesed how PYR resilience to acute alcohol is impacted after animals were repeatedly exposed to alcohol via home cage 2BC drinking for 7 weeks. Given that chronic alcohol alters synaptic plasticity and cognitive function^6, 8^, we expected mice with repeated alcohol exposure to display reduced PYR resilience in response to acute alcohol compared to alcohol naïve mice. In agreement with this notion, our results suggest that unlike alcohol naïve mice, mice with alcohol history display a suppression of PYR activity in response to ip injection of 2.5g/kg EtOH (Fig. 6B). These results suggest that functional neuroprotection conferred in part by VIP neuron synchronization and muscarinic signaling in response to acute alcohol may weaken over time with continued alcohol exposure.

Taken together, our findings suggest that the PFC engages a neuroprotective circuit mechanism in which GABAergic interneurons adjust their activity to counteract the disruptive effects of alcohol on excitatory output. The observed increase in VIP neuron pairwise correlation may contribute to the apparent resilience of PYR neurons through increased disinhibition. This enhanced VIP synchrony may be partly mediated by muscarinic signaling, reflecting the influence of neuromodulatory systems in maintaining cortical stability under the effects of alcohol.

## Acknowledgement

This work was supported by grants from the National Institute of Alcohol Abuse and Alcoholism and the NIH Office of the Director (R01-AA030594), Brain and Behavior Research Foundation (NARSAD Young Investigator Award to R.H.), and American Heart Association (predoctoral fellowship to Y.E.K.)

## Supplemental Information

### Supplemental Methods

#### Surgical Procedures

Anesthetized mice were secured in a stereotaxic frame, and scalp hair was removed using a depilatory cream (Nair). The scalp was disinfected with alternating applications of povidone–iodine and 70% ethanol. The scalp was excised to sufficiently expose the skull, and connective tissues were cleared following treatment with 3% hydrogen peroxide. The skull surface was lightly abraded with a dental drill to improve adhesion. After scalp exposure, a 3 mm craniotomy was made centered over the ACC (coordinate from bregma: AP = +0.3 mm ML = 0) and the midline, and viral vectors were delivered using a Nanoject III (Drummond Scientific) with pulled glass micropipettes. A total volume of 200 nL of AAV carrying Cre or Flp dependent GCaMP or syn-GCaMP was injected into the ACC (coordinate from pia: AP = +0.3 mm, ML = +/- 0.3, DV = -0.4; pGP-AAV-syn-jGCaMP8s-WPRE, AddGene 162374-AAV1; pAAV-Syn-FLEX-GCaMP6s-WPRE-SV40, AddGene 100845-AAV9; pAAV-Ef1a-fDIO-GCaMP6s, AddGene 105714-AAV8). Following injection, the pipette was left in place for an additional 5 minutes to minimize backflow before being slowly withdrawn. The chronic cranial window was constructed from a 5 mm coverslip (Warner Instruments) bonded to two 3 mm coverslips using optical UV-curing adhesive. The window was gently positioned over the craniotomy with the 5 mm coverslip on top, secured using the stereotaxic arm, and sealed to the skull with dental acrylic (C&B Metabond) mixed with mica powder to reduce light reflection. A custom-designed stainless-steel headplate (eMachineShop) was positioned over the skull and similarly affixed using dental to the skull. After surgery, animals were placed in a warmed recovery cage with DietGel Boost and monitored until they recovered from anesthesia. Mice were singly housed thereafter and allowed to recover for at least one week before imaging experiment.

##### Two photon calcium imaging

Before each recording session, mice were head-fixed and allowed to habituate for 10 minutes. Following habituation, a 10-minute pre-injection baseline recording was collected. Mice then received an intraperitoneal (i.p.) injection of either saline or ethanol while remaining head-fixed, and imaging was continued in the same field of view for 40 minutes post-injection to monitor for alcohol-induced changes in neuronal activity. An averaged image of the field of view was saved at both 1× and 2× digital zoom for each session to serve as a reference for ensuring that distinct fields of view and non-overlapping neuronal populations were recorded across sessions. Only a single dose of ethanol or saline was delivered for each imaging session. An average of 5 to 7 unique field of views were imaged per animal.

##### Intermittent-access two-bottle choice alcohol drinking

Mice were subjected to an intermittent-access two-bottle choice paradigm. Mice were given 24h access to two bottles, one containing 20% (v/v) EtOH and the other containing water, on alternating days of the weekday, with water available ad libitum. On non-drinking days, the EtOH bottle was removed and replaced with water. Bottle positions were alternated between drinking sessions to minimize side preference (see additional details in Supplemental Methods). EtOH and water consumption were determined by weighing bottles before and after each 24-h drinking session. Fluid loss due to leakage or evaporation was estimated using bottles placed on empty control cages and was subtracted from measured consumption. EtOH intake was calculated as grams of ethanol consumed per kilogram of body weight (g/kg), and EtOH preference was calculated as the volume of ethanol solution consumed relative to total fluid consumption. Mice completed 12 EtOH drinking sessions over 4 weeks, after which the mice were given chronic window surgery and injected with AAV-syn-GCaMP8s for two-photon imaging. One day post-surgery, mice were allowed to resume home cage drinking for another 3 weeks before being imaged.

##### Ex vivo slice electrophysiology

VIP-IRES-Cre: L10a mice were used to obtain whole-cell patch-clamp recordings from VIP + cells in the anterior cingulate cortex (ACC). Following rapid decapitation, brains were extracted and immersed in chilled sucrose cutting solution (194 mM sucrose, 20 mM NaCl, 4.4 mM KCl, 2 mM CaCl_2_, 1 mM MgCl_2_, 1.2 mM NaH_2_PO_4_, 10 mM d-glucose, and 26 mM NaHCO) oxygenated with 95% O_2_/5% CO_2_. Coronal sections (300 µM) containing the ACC were collected using a Compresstome VF-510-OZ (Precisionary Instruments) and recovered for 30 minutes in 35°C oxygenated artificial cerebrospinal fluid (aCSF; 124 mM NaCl, 4.4 mM KCl, 1 mM NaH2PO4, 1.2 mM MgSO4, 10 mM D-glucose, 2 mM CaCl2, and 26 mM NaHCO3) prior to recording. A potassium gluconate-based internal solution (135 mM K-gluconate, 5 mM NaCl, 2 mM MgCl2, 10 mM HEPES, 0.6 mM EGTA, 4 mM Na2ATP, 0.4 mM Na2GTP) was used to conduct intrinsic excitability experiments. Ethanol was bath applied during intrinsic excitability experiments at a concentration of 20 mM. Recording pipettes (2–4 MΩ) were pulled from thin-walled borosilicate glass capillaries using a P95 pipette puller (Sutter Instruments). Signals were acquired using an Axon Multiclamp 700B amplifier (Molecular Devices), digitized at 10 kHz, filtered at 3 kHz, and analyzed in Easy Electrophysiology. Series resistance (*R*_s_) was monitored without compensation, and changes in *R*_s_ exceeding 20% were used as exclusion criteria.

##### Pharmacology during two photon calcium imaging

A subset of mice were given i.p. injections of 2mg/kg of mecamylamine (nicotinic cholinergic receptor antagonist; Cayman Chemical CAYM-14602-10) or scopolamine (muscarinic cholinergic receptor antagonist; Bio-Techne 100505-844) and returned to their home cage for 20 minutes. Mice were then habituated to head fixation under the two photon microscope for 10 minutes, following which we recorded the pre-injection baseline activity for 10 minutes. Mice were imaged for another 40 minutes after i.p. injection of 2.0g/kg of alcohol.

##### VIP optogenetics methods

VIP-Cre mice were injected with a 1:1 mixture of AAV viruses expressing syn-GCaMP8s and syn-ChR2-mCherry. Photostimulation was performed with full-field illumination of a blue LED (473nm, ∼5mW, Thorlabs). PMTs were mechanically shuttered during the photostimulation to prevent damage. In each field of view we performed 10 photostimulation trials every minute. To define individual neurons as excited or inhibited by photostimulation, we performed a Wilcoxon signed-rank test to compare activity before and after photostimulation (time window, -0.5 to -0.1 before, 0.1 to 0.5s after). Neurons with p < 0.01 were considered significantly modulated.

##### GCaMP fluorescence signal processing and analysis

Calcium imaging data were processed using Suite2P^46^ for semi-automated detection of neuronal somata. Image sequences from the pre and post-injection imaging blocks were concatenated, and motion correction was applied using the non-rigid registration algorithm in Suite2P to correct for x–y displacements across blocks. Neuronal regions of interest (ROIs) were identified by clustering spatially adjacent pixels with correlated fluorescence time courses. For each ROI, Suite2P also generated a surrounding neuropil mask that excluded neighboring neuronal ROIs. All automatically detected ROIs were manually inspected in the Suite2P GUI, and any non-somatic ROIs were excluded, while missed neurons were added manually.

To reduce neuropil contamination, the corrected somatic fluorescence at each time point (t) was calculated as: F_t_ = F_soma_t_ – (0.7 x F_neuropil_t_)^47^. Neuronal activity was expressed as ΔF/F, computed as ΔF/F(t) = (F(t) – F₀) / F₀, where F₀ was defined as the mode of the fluorescence distribution (estimated using MATLAB’s ksdensity function). ΔF/F traces were then z-scored relative to the pre-injection 10-minute baseline.

Calcium transients were identified as positive deflections in the z-scored ΔF/F signal. Transients were detected using the MATLAB ‘findpeaks’ function with a minimum prominence of 0.5 zscore and a minimum half-width of 8 imaging frames for GCaMP6s sensors or 6 imaging frames for GCaMP8s sensors (∼500 ms). The frequency of calcium transients was defined as the number of detected calcium peaks per minute. The prominence of each peak was defined as the vertical distance between the peak amplitude and the higher of the two local minima on either side.

To analyze how alcohol alters the activity of ACC neurons across time and doses, event rate, prominence, and width were computed in 5-minute bins and normalized to the mean saline condition for each animal as (alcohol – saline)/saline. ΔF/F was adjusted as (alcohol – saline). To examine sustained alcohol effects, event rate, prominence, width, and ΔF/F were also averaged over the last 10 minutes of each session and normalized to saline as described above. Data were then analyzed using one-sample t-tests against 0 (no change from baseline).

To identify population of neurons that exhibit an increase or decrease in activity following acute alcohol, we generated animal-specific null distributions from saline sessions. For each animal, saline session event rate was computed for the pre-injection period and final 10 minutes post injection. A change in event rate was calculated as Δevent rate = event rate_post_ – event rate_pre_ from all neurons recorded during the saline sessions and used to create a null distribution. The 2.5^th^ and 97.5^th^ percentile of these distributions were used to define animal-specific lower and upper thresholds. Neurons recorded during ethanol challenge with activity exceeding the 97.5^th^ percentile of the distribution were classified as increase and neurons with activity changes below the 2.5^th^ percentile were classified as decreased. All other neurons were classified as unchanged. To visualize activity dynamics of these subpopulations, neurons categorized as increased, decreased, or unchanged were grouped according to their event rate- or prominence-based classifications. Event rate and event prominence were then recomputed in consecutive 5-minute bins across the recording. For each imaging session, neuronal responses within a category were averaged to generate population time courses, which were subsequently pooled across animals within each treatment condition.

Correlation analyses were performed to assess the similarity of activity patterns across simultaneously imaged neurons. For each imaging session, z-scored ΔF/F traces were used to calculate pairwise Pearson correlation coefficients between all unique neuron pairs. Correlation values for all pairs in a recording session were averaged together to estimate the degree of synchronization across the population. To assess how alcohol affects the coordinated activity of ACC neurons across time and doses, session-averaged pairwise Pearson correlations were computed in 5-minute bins and data from each condition (saline, 0.5, 1.5, 2.0, and 2.5 g/kg) were normalized to the pre-injection average to account for baseline differences in synchronization. The normalized data from the final 10 minutes of the session were averaged and compared using a one-way ANOVA.

All analyses comparing averages across doses after alcohol injection were restricted to the last 10 minutes of the recording, 30 minutes post injection. All data are presented as mean ± SEM.

---

**Supplemental figure 1.**
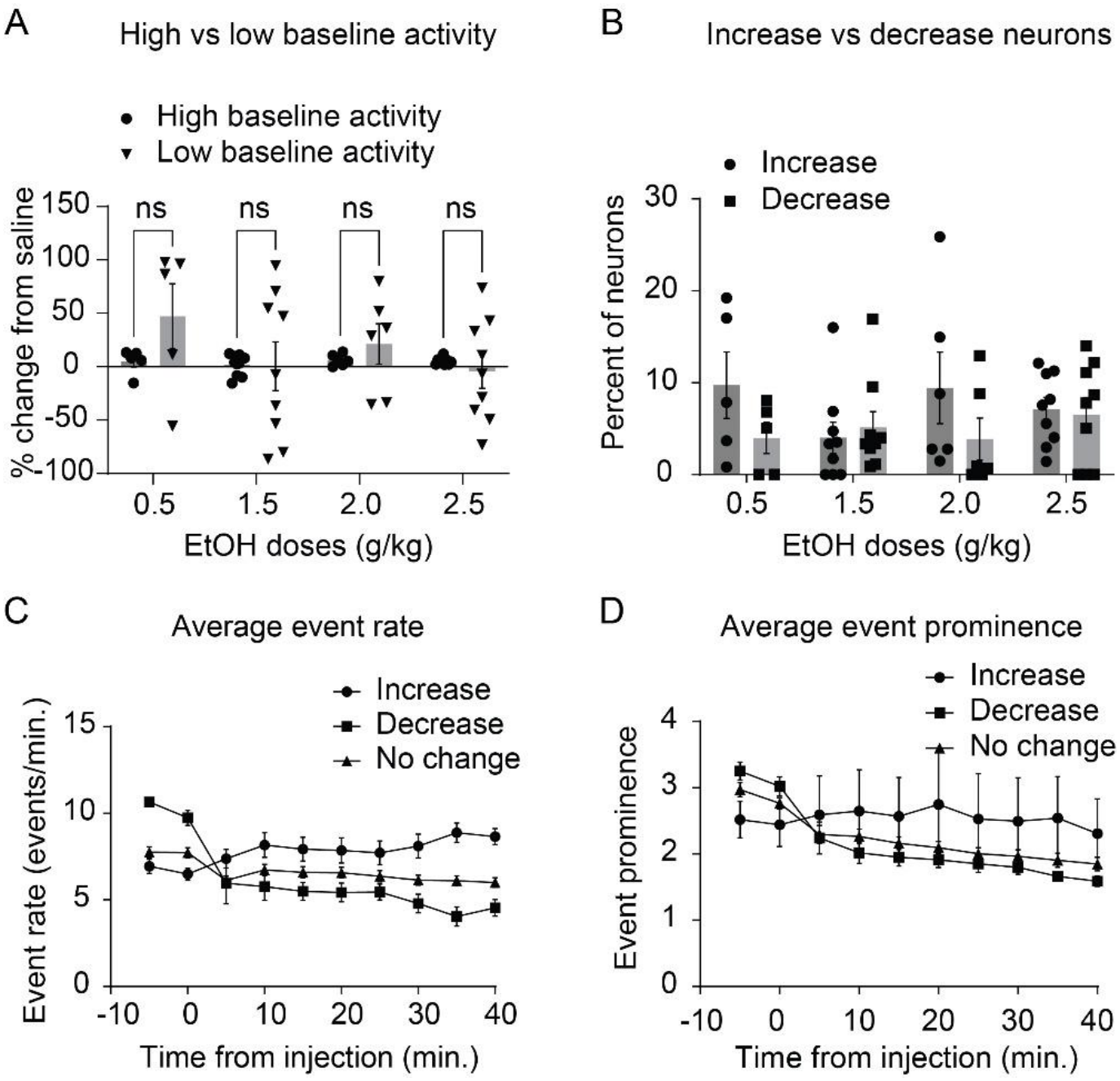
Alcohol has minimal effect on activity of subgroups of ACC PYRs defined based on activity metrics. (A) Baseline activity does not predict alcohol-induced changes in pyramidal neuron activity. Neurons were classified within each session as high-activity (upper quartile) or low-activity (lower quartile) based on pre-injection event rates. Event rates during the final 10 min following EtOH administration were normalized to the saline condition and expressed as percent change from saline. A mixed-effects model revealed no significant effect of dose, activity, or their interaction on normalized event rate during the final 10 min. Dose: F(2.341, 18.73) = 1.003, p = 0.397; activity: F(1, 8) = 1.210, p = 0.303; dose × activity: F(2.482, 8.272) = 1.363, p = 0.315. Data are shown as mean ± SEM. n = 5 animals for 0.5g/kg, n = 9 for 1.5g/kg, n = 6 animals for 2.0g/kg, and n = 9 animals for 2.5g/kg in all panels. (B) EtOH does not alter the proportion of pyramidal neurons exhibiting increased or decreased activity relative to saline injections. Pyramidal neurons were classified based on whether their event rates increased or decreased relative to baseline following alcohol administration (see Methods). The percentage of neurons in each category was quantified across alcohol doses. A mixed-effects model found no significant effects of dose, activity modulation, or their interaction on the percentage of neurons showing increased or decreased activity. Dose: F(1.184, 9.471) = 0.662, p = 0.461; activity pattern: F(1, 8) = 2.456, p = 0.156; dose × activity pattern: F(1.916, 6.388) = 1.673, p = 0.260. Data are shown as mean ± SEM. (C) Event rate dynamics of pyramidal neuron subpopulations following EtOH administration. Mean event rates were calculated in 5 min bins for neurons classified as exhibiting increased, decreased, or unchanged activity following EtOH administration. Data are shown as mean ± SEM. (D) Same as C, but for event prominence.

**Supplemental Figure 2.**
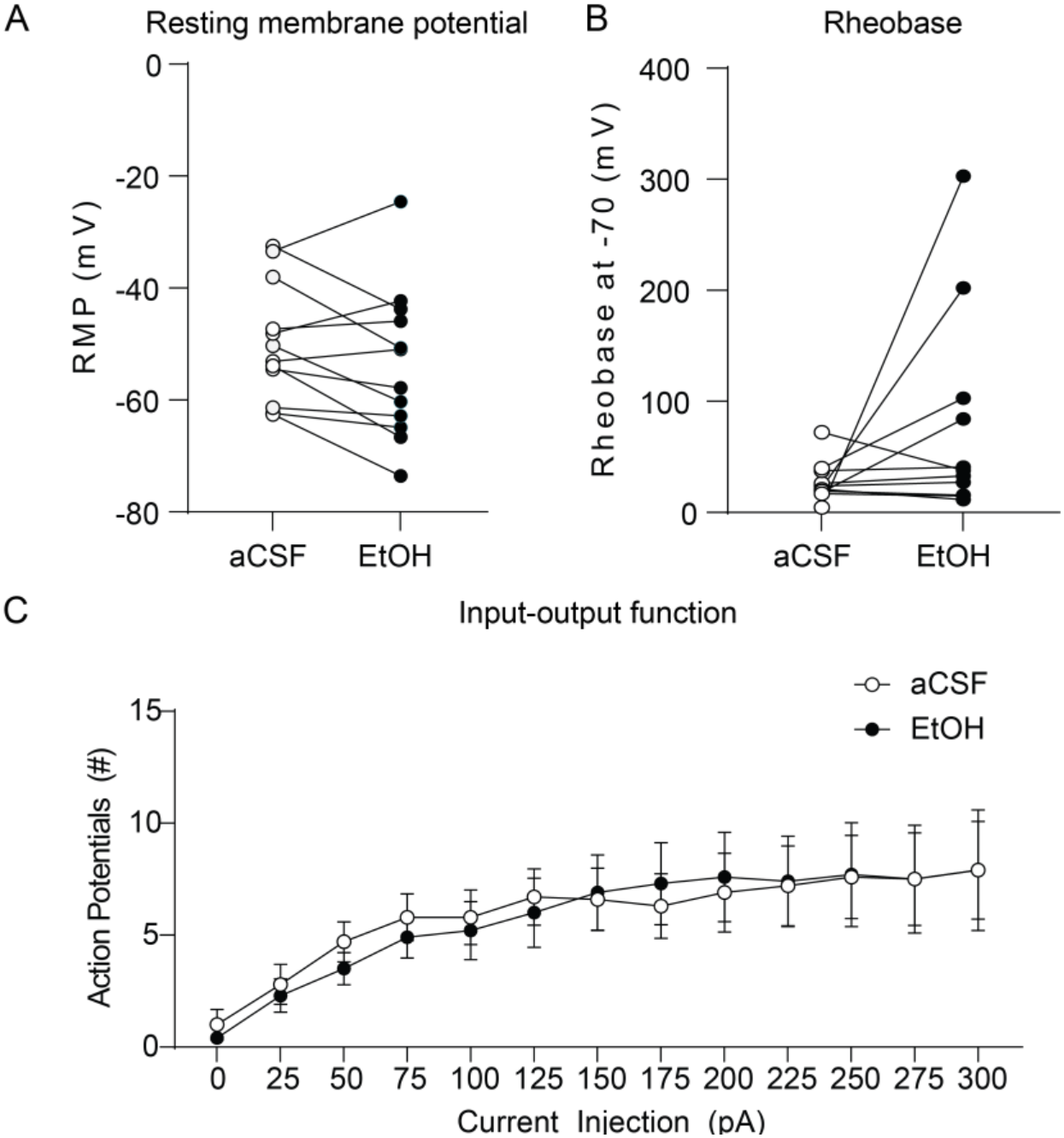
20mM EtOH does not alter intrinsic excitability of ACC VIP interneurons. (A) Bath application of 20mM EtOH did not alter resting membrane potential (RMP; t = .7925, df = 22, p = 0.44) (B) Bath application of 20mM EtOH did not impact minimum amount of current required for an action potential to fire (rheobase; t = 1.82, df = 20, p = 0.08). (C) Bath application of 20mM EtOH did not impact the number of action potentials fired in response to increasing stepwise current (F(1, 18) = 0.01, p = 0.92)

**Supplemental figure 3.**
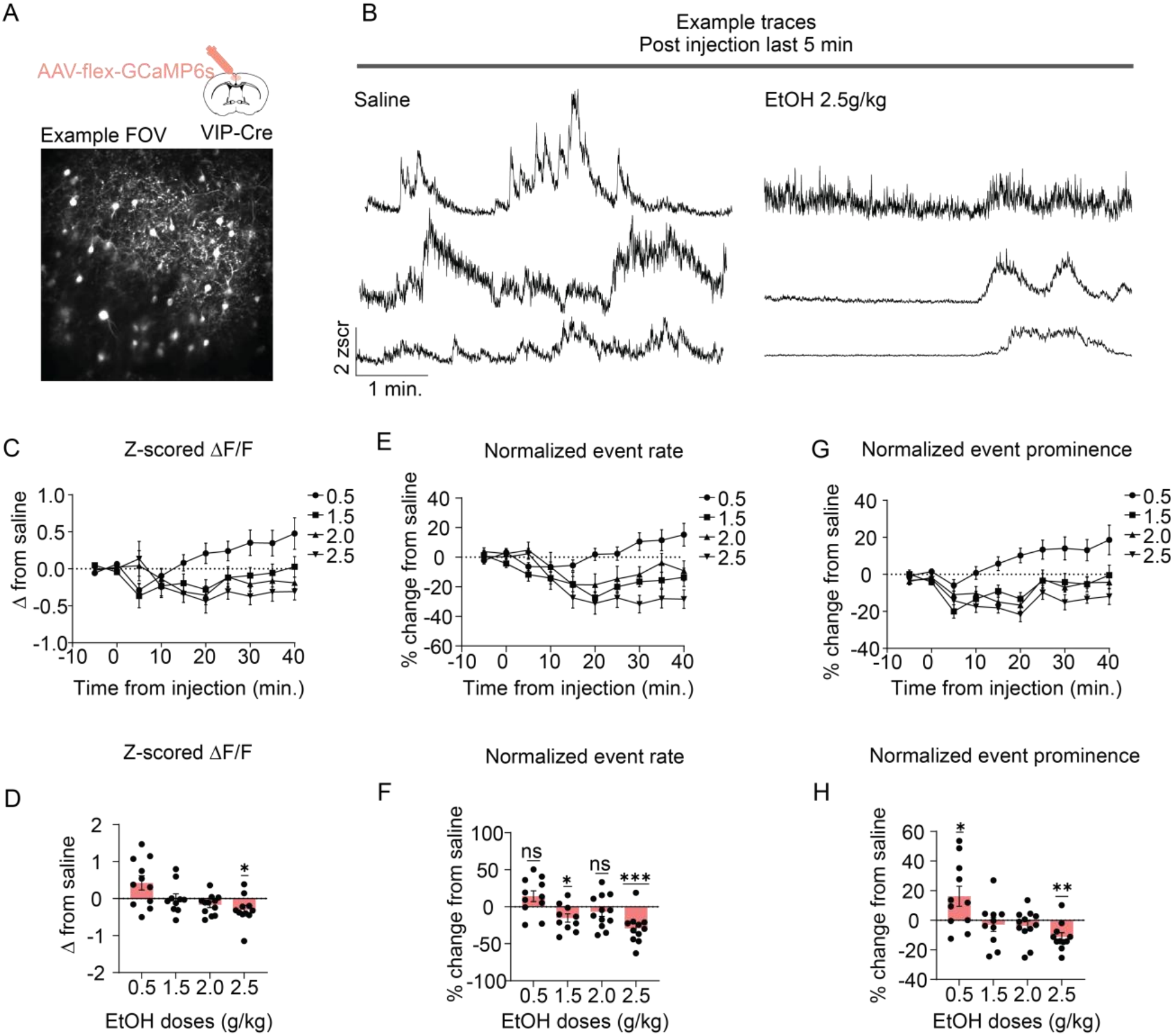
Alcohol decreases in vivo activity of VIP interneurons. (A) Two photon calcium imaging of VIP interneurons. VIP-Cre mice expressing AAV-flex-GCaMP6s were imaged in the ACC. An example field of view is shown. (B) Representative calcium traces from three example neurons during the final 5 min following saline or 2.5 g/kg EtOH administration are shown. (C) Time course of z-scored ΔF/F activity across 5 min time bins expressed relative to saline. (D) Mean z-scored ΔF/F activity across EtOH doses during the final 10 min. A significant decrease in VIP activity was observed at 2.5 g/kg alcohol (t = 2.64, df = 10, p = 0.0248), whereas lower doses were not significant: 0.5 g/kg (t = 2.20, df = 10, p = 0.0529), 1.5 g/kg (t = 0.026, df = 9, p = 0.9801), and 2.0 g/kg alcohol (t = 2.19, df = 11, p = 0.0508). n = 12 animals for saline and 2.0g/kg,n = 11 animals for 0.5g/kg and 2.5g/kg, and n = 10 animals for 1.5g/kg; all statistical tests were performed using a one sample t test against zero. (E) Percent change in event rate across time relative to saline. (F) Same as D, but for event rate. Event rate was significantly reduced at 1.5 g/kg (t = 2.72, df = 9, p = 0.0237) and 2.5 g/kg alcohol (t = 4.70, df = 10, p = 0.0008), whereas 0.5 g/kg and 2.0 g/kg alcohol were not significant. (G) Same as E, but for event prominence. (H) Same as F, but for event prominence. Event prominence was significantly altered at 0.5 g/kg (t = 2.39, df = 10, p = 0.0378) and significantly reduced at 2.5 g/kg alcohol (t = 4.03, df = 10, p = 0.0024), whereas no significant changes were observed at 1.5 g/kg (t = 0.62, df = 9, p = 0.5486) or 2.0 g/kg alcohol (t = 1.18, df = 11, p = 0.2635).

**Supplemental figure 4.**
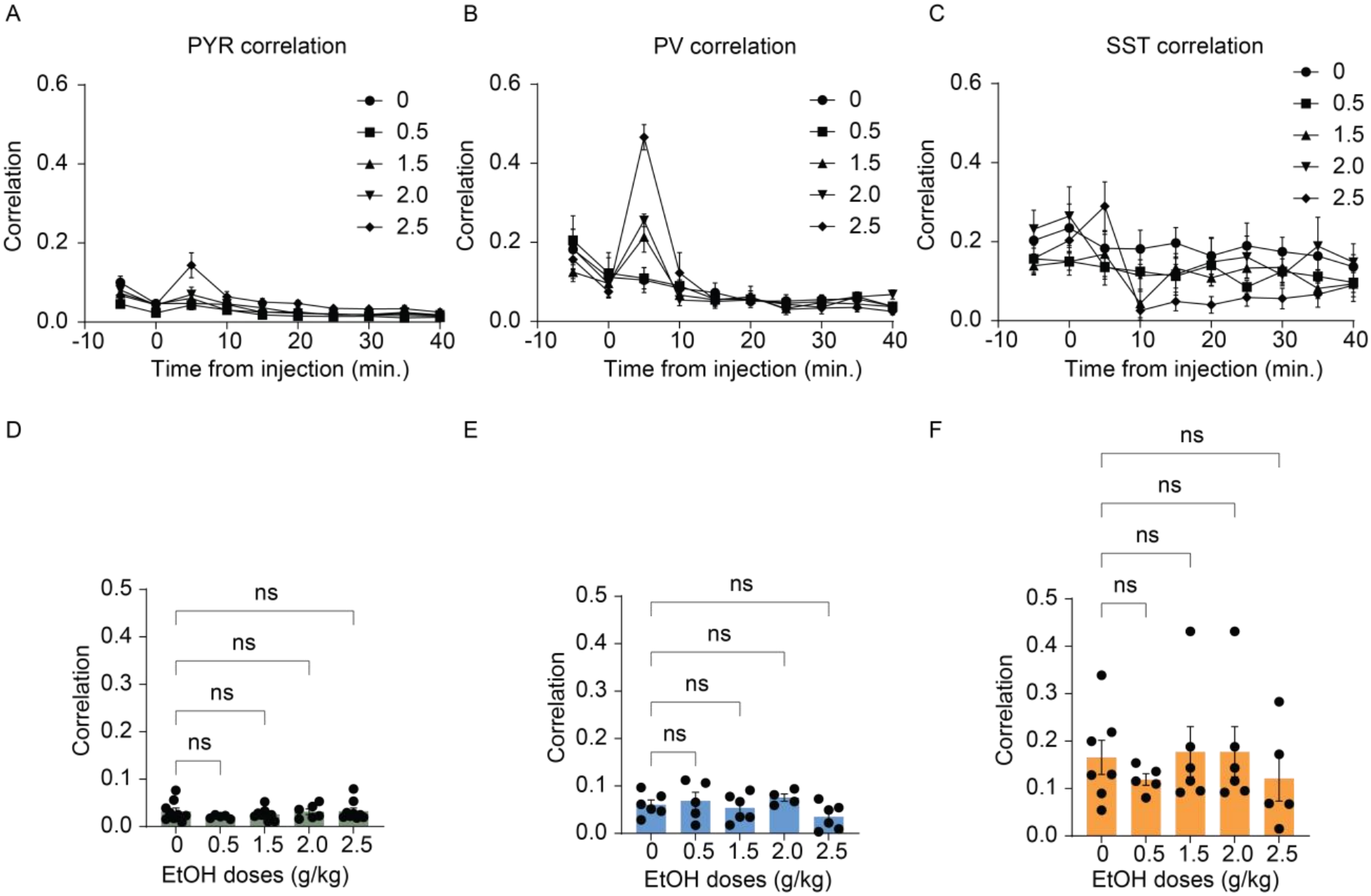
Alcohol has no effect on pairwise correlation of other ACC neuronal subtypes. (A–C) Time course of mean pairwise correlation for pyramidal neurons (PYR, A; n = 5 animals for 0.5g/kg, n = 9 for 1.5g/kg, n = 6 animals for 2.0g/kg, and n = 9 animals for 2.5g/kg), parvalbumin interneurons (PV, B; n = 5 animals for 0.5g/kg, n = 6 animals for 1.5g/kg, n = 4 animals for 2.0g/kg, and n = 6 animals for 2.5g/kg), and somatostatin interneurons (SST, C; n = 5 animals for 0,5, 1.5, and 2.5g/kg, and n = 6 animals for 2.0g/kg) across alcohol doses (0–2.5 g/kg). Correlations were computed in 5 min bins before and after injection. Values represent mean ± SEM across animals. (D–F) Quantification of mean pairwise correlation during the final 10 minutes of the post-injection period for PYR (D), PV (E), and SST (F) neurons. Each point represents an individual animal and bars indicate mean ± SEM. Statistical tests performed with a mixed-effects model showed no significant differences in correlation across alcohol doses for any cell type when comparing to the saline injection.

**Supplemental figure 5.**
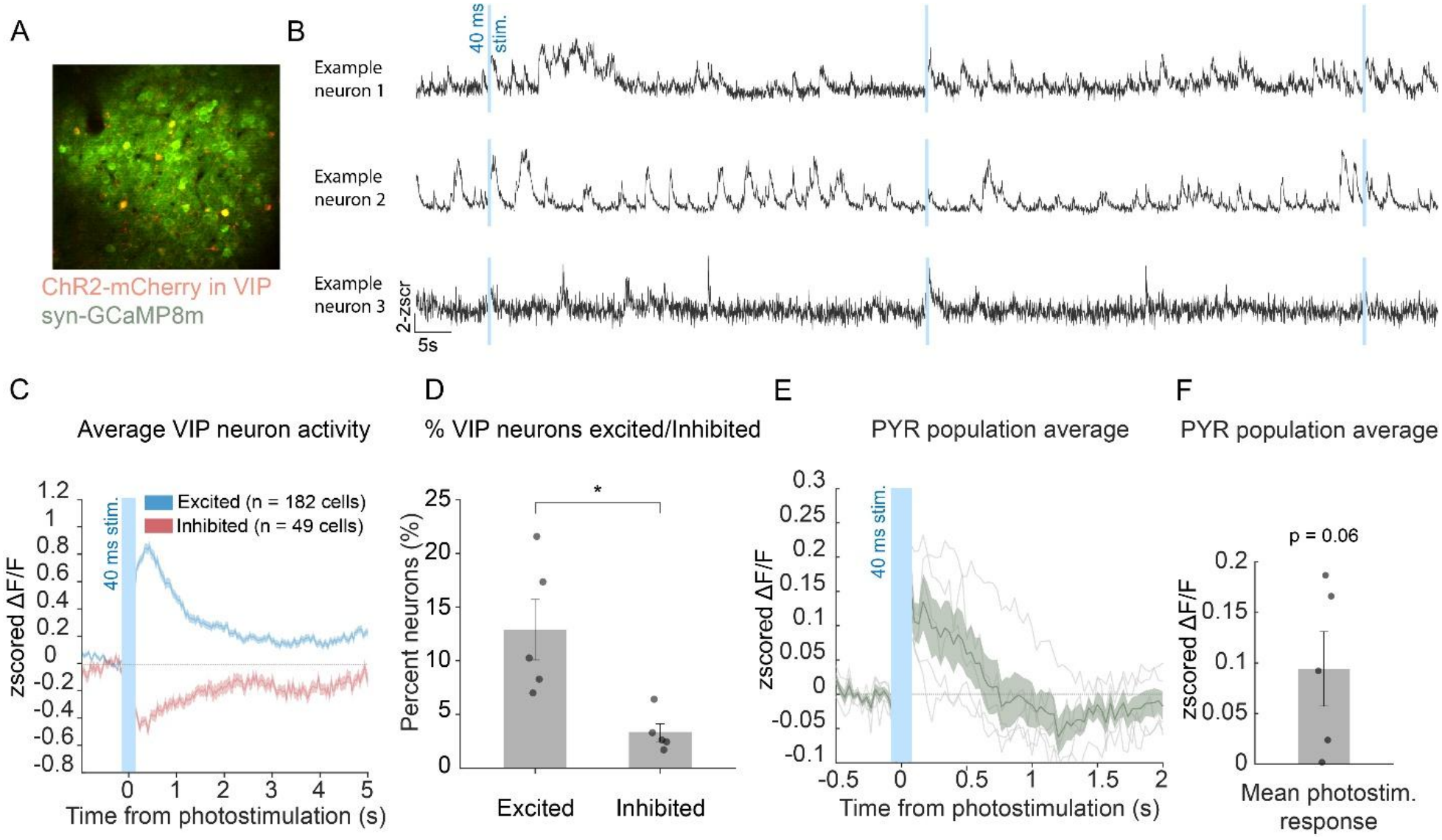
Optogenetic activation of ACC VIP neurons leads to increase in average population activity of pyramidal neurons. (A) Example field of view from VIP-Cre animal expressing ChR2 in VIP neurons and syn-GCaMP8m in putative pyramidal neurons (left). Example traces from a single VIP neuron and two putative pyramidal neurons. Blue line represents optogenetic photostimulation. (right). (B) Effect of 40ms photostimulation of VIP neurons on three example syn-GCaMP expressing cells. (C) Activity of neurons significantly excited and inhibited by VIP neuron photostimulation (n = 182 excited and 49 inhibited neurons from 5 sessions across 3 mice). (D) Percent of neurons excited and inhibited across recording sessions (n = 5 sessions from 3 mice; paired t-test, t = 3.0, df = 4, p = 0.039). (E) Effect of photostimulation on population-level putative pyramidal neuron activity. Activity of neurons recorded in the same FOV was averaged together. (n = 5 sessions from 3 mice). (F) Mean population response to VIP neuron photostimulation (n = 5 sessions from 3 mice; paired t-test, t = 2.548, df = 4, p = 0.06)

**Supplementary figure 6.**
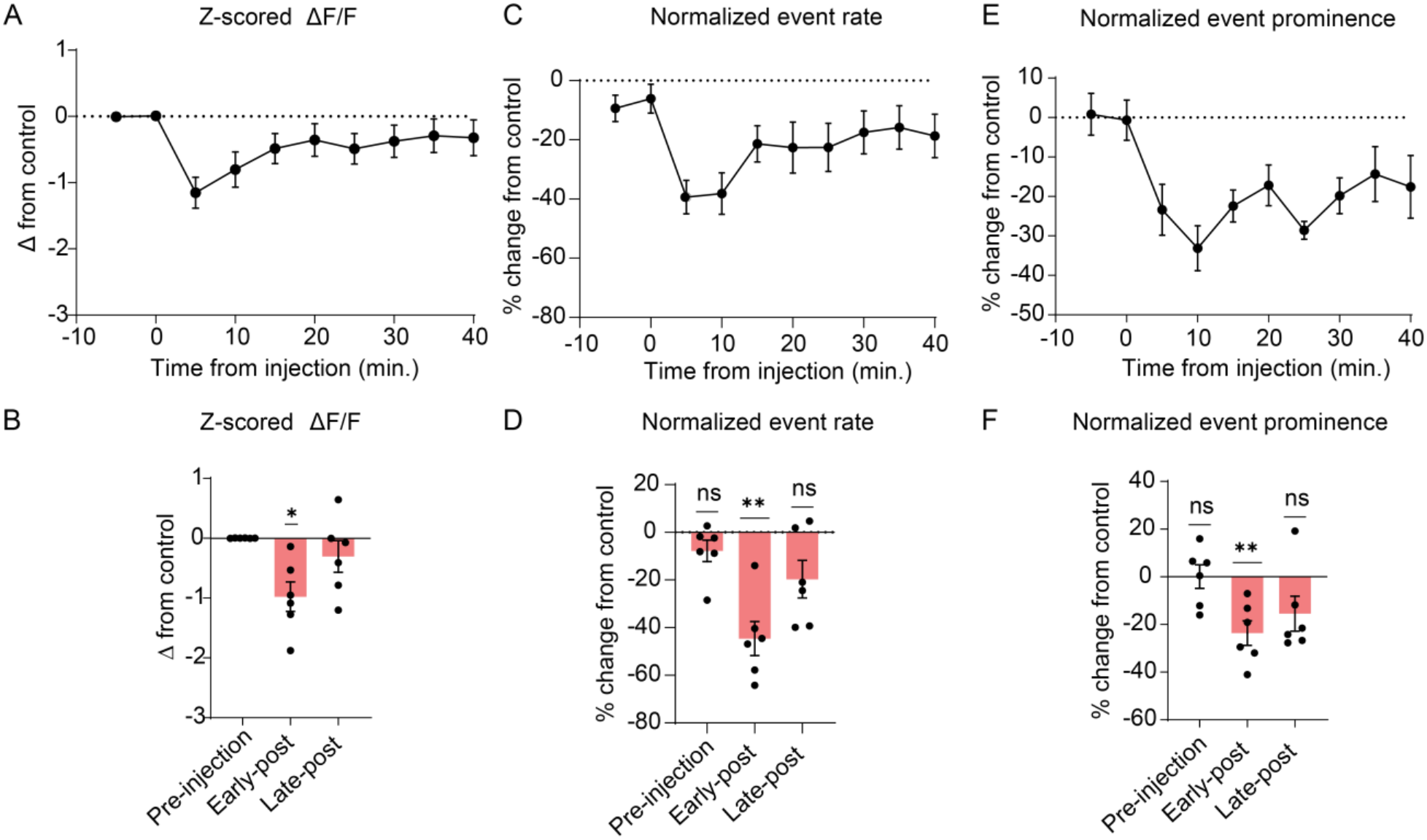
Effect of muscarinic cholinergic receptor antagonism on VIP neuron activity. (A) Time course of VIP interneuron z-scored ΔF/F following alcohol administration with muscarinic antagonism. Signals were subtracted from the control condition in which mice only received EtOH injection and analyzed in 5 min bins across the imaging session. For all panels, n = 6 animals. (B) Quantification of saline-adjusted z-scored ΔF/F activity for the last 10 min. of the imaging session. Mean activity was calculated for the pre-injection, early post-injection, and late post-injection periods and control data (ethanol alone) over the same timepoints were subtracted. Each point represents an individual animal and bars represent mean ± SEM. One sample t test against zero revealed a significant reduction in activity during the early post-injection period (t = 3.98, df = 5, p = 0.0106), whereas pre-injection (t = 0.87, df = 5, p = 0.42) and late post-injection (t = 1.15, df = 5, p = 0.30) periods were not significantly different. (C) Same as A, but for event rate. Signals were normalized relative to control conditions. (D) Same as B, except for quantification of event rate. Event rates were calculated from detected calcium transients and expressed as percent change from control. One sample t tests revealed a significant reduction in event rate during the early post-injection period (t = 6.27, df = 5, p = 0.0015), whereas pre-injection (t = 1.74, df = 5, p = 0.14) and late post-injection (t = 2.49, df = 5, p = 0.055) periods were not significantly different from baseline. (E) Same as C, but for event prominence. (F) Same as D, except for quantification of normalized calcium event prominence. One sample t tests revealed a significant reduction in event prominence during the early post-injection period (t = 4.55, df = 5, p = 0.0061), whereas pre-injection (t = 0.02, df = 5, p = 0.98) and late post-injection (t = 2.11, df = 5, p = 0.088) periods were not significantly different from baseline.

**Supplemental figure 7.**
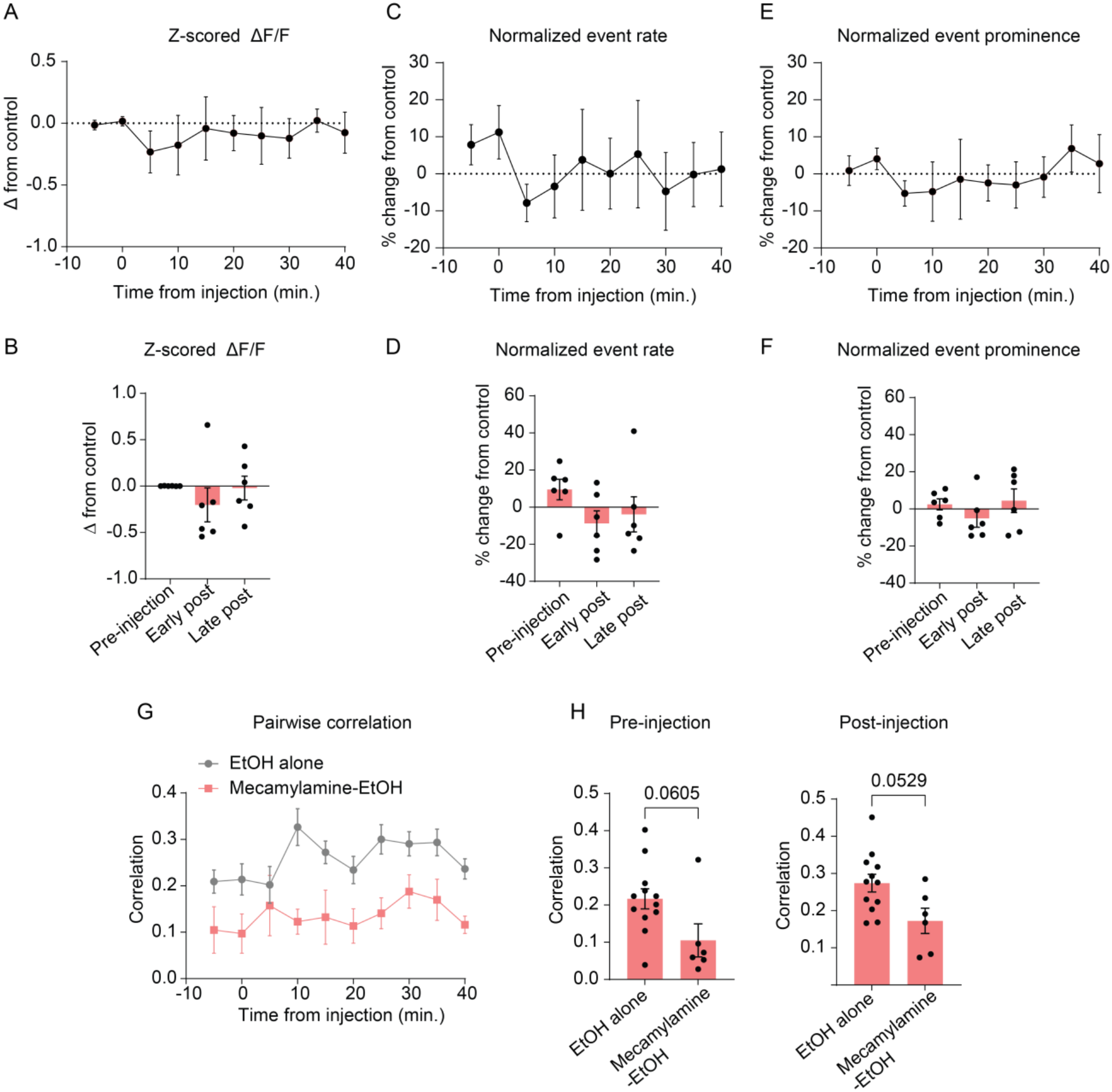
Effect of nicotinic cholinergic receptor antagonist mecamylamine on VIP neurons. (A) Time course of VIP interneuron z-scored ΔF/F following alcohol administration with nicotinic antagonism. Signals were subtracted from the control condition in which mice only received EtOH injection and analyzed in 5 min bins across the imaging session. For all panels, n = 12 animals for group that only received ethanol and n = 6 for group that received mecamylamine pretreatment. (B) Quantification of saline-adjusted z-scored ΔF/F activity for the last 10 min. of the imaging session. Mean activity was calculated for the pre-injection, early post-injection, and late post-injection periods and control data (ethanol alone) over the same timepoints were subtracted. Each point represents an individual animal and bars represent mean ± SEM. One-sample t tests against zero revealed a significant difference in normalized z-scored ΔF/F during the pre-injection period (t = 2.83, df = 5, p = 0.0368), whereas early post-injection (t = 1.11, df = 5, p = 0.3195) and late post-injection (t = 0.17, df = 5, p = 0.8749) periods were not significantly different from zero. (C) Same as A, but for event rate. Signals were normalized relative to control conditions. (D) Same as B, but for event rate. One-sample t tests against zero did not show significant difference from zero during the pre-injection (t = 1.72, df = 5, p = 0.1466), early post-injection (t = 1.29, df = 5, p = 0.2527), or late post-injection (t = 0.41, df = 5, p = 0.7016) periods. (E) Same as C, but for event prominence (F) Same as D, but for event prominence. One-sample t tests against zero did not show significant difference from zero during the pre-injection (t = 0.82, df = 5, p = 0.4472), early post-injection (t = 1.03, df = 5, p = 0.3508), or late post-injection (t = 0.69, df = 5, p = 0.5200) periods.

